# Synthetic dissection identifies sequence and architecture dependencies of a regulatory landscape across evolution

**DOI:** 10.64898/2026.12.04.771432

**Authors:** Gianluca Zambanini, Nico Alavi, Hyunchang Oh, Anna A. Monaco, Stefan A. Haas, Andreas Magg, Philipp Kurbel, Natalia Benetti, Martin Vingron, Daniel M. Ibrahim, Stefan Mundlos, Alessa R. Ringel, Gabriel R. Cavalheiro

**Author notes:** These authors contributed equally (Gianluca Zambanini, Nico Alavi).

## Abstract

Developmental gene expression depends on the coordinated activity of cis-regulatory elements (CREs) embedded in large genomic landscapes. However, how the composition and variation of sequences influence CREs regulatory output and how that changes during evolution remains poorly understood. To investigate these questions, we generated synthetic landscapes based on a 50kb enhancer cluster regulating *Fgf8* expression and quantified activity in mice *in vivo* with a dual-fluorescence reporter. When inserted into a safe harbor locus, the reconstructed landscape functioned autonomously and remained robust to alterations of CRE order and spacing. In contrast, orthologous human, bat and snake landscapes recapitulated mouse expression patterns but with cell-type-specific shifts in activity. For instance, the snake landscape was inactive in the limb and replacing the native mouse locus with the snake region produced severe limb shortening while preserving brain patterning. Deep learning models predicting cell-type specific chromatin accessibility linked such differences to evolutionary sequence variants, including a primate-specific AluSc insertion that confers gain of limb enhancer activity. Our approach combining synthetic genomics and machine learning unravels how sequence, but not architectural configuration, modulates the transcriptional output of a large developmental regulatory landscape.

## Introduction

The regulation of developmental genes in vertebrates often relies on ensembles of regulatory elements acting over large distances in so called regulatory landscapes ^1^. Several factors besides the enhancer sequence itself are thought to be essential for precise and robust expression patterns during embryonic development. This includes the number of tissue-specific enhancers, their arrangement in the locus, the 3D organization of the locus, their interaction with other (non-enhancer) regulatory elements, and their connectivity with target promoters ^2,3^. Such regulatory domains often show a high degree of conservation across evolutionary time scales ^4^. Not only the sequence of regulatory elements, but also their relative positioning often remains unchanged over millions of years of evolution ^5^. Disruptions to this order appear to be rare and, if present, can be associated with the acquisition of novel traits ^6^, or human disease ^7^.

Despite these insights and recent advances in our understanding of regulatory mechanisms and how they may drive phenotypic evolution, the interplay of regulatory layers and a grammar of regulatory landscapes remain elusive. This is partly due to the technical challenges posed by the size of such landscapes. De novo synthesis of large genomic sequences and their site-directed insertion into the mouse genome offer new opportunities for studying the functioning and integrity of regulatory landscapes ^8,9^. Furthermore, the regulation of complex developmental gene expression in space and time requires *in vivo* model systems, coupled to cell-type resolved measurements, to decipher the cis-regulatory logic. Finally, machine learning approaches have started showing that cell-type-specific sequence-to-function models can be transferred across species, offering a route to reveal functional sequence variation across evolution ^10,11^.

Here we present the use of synthetic genomics combined with large scale genome engineering to investigate how regulatory landscapes drive precise transcriptional levels *in vivo* across tissues and evolutionary timescales. As a test bed we chose a 50kb regulatory region containing a set of enhancers regulating *Fgf8*. FGF8 is a morphogen expressed in signaling centers essential for limb (apical ectodermal ridge, AER), brain (mid-hindbrain boundary, MHB and rostral forebrain), tail bud and face development, structures that show a high degree of specialization and phenotypic adaptation across species ^12–14^. Synthetic versions of this enhancer cluster were inserted at a safe-harbor locus and the regulatory output measured by a dual reporter assay. We find that, despite highly conserved synteny across vertebrates, the enhancer cluster is robust to architectural perturbations including alterations in spacing, position and orientation, with the exception of enhancer deletions. In contrast, sequence divergence within enhancers present in orthologous landscapes from human, bat and snake drives species- and tissue-specific changes in landscape activity. For example, we show that the snake landscape loses all activity in the limb AER while remaining highly active at the MHB. Deep learning models trained on chromatin accessibility from FGF8-marked signaling-centers identify sequence variants underlying these differences.

This includes a modified primate-specific AluSc insertion that conferred enhancer activity in the AER. Our study identifies sequence changes rather than architectural rearrangements as determinants of regulatory landscape activity variation in evolution.

## Results

### Synthetic reconstruction of a 50kb Fgf8 enhancer cluster recapitulates its native activity in vivo

Investigating how regulatory landscapes govern developmental gene expression requires technologies for large scale sequence manipulation and a model system that allows to capture transcriptional dynamics and patterns across different tissues. We therefore adapted recently developed synthetic genomics technologies ^15^ ^16^ ^9^ and combined them with genomic editing for site-directed insertions. Briefly, we assembled YAC/BACs in yeast containing custom-designed regulatory landscapes and integrated them at a neutral genomic site in mouse embryonic stem cells (mESCs). To do this, we placed a landing pad at the H11 safe-harbor locus containing a PhiC31 attB site, and flanked it by five tandem CTCF-binding sites to insulate it from neighboring regulatory elements (Fig. S1). Next, a single copy of the YAC/BAC carrying an attP recognition site was delivered and unwanted sequence parts were removed using the Cre/Lox system (Fig. 1b, S1). We synthesized all landscapes from *Mus musculus castaneus* DNA to permit discrimination from endogenous C57BL/6 × 129 alleles in downstream genomic analyses and monitored the landscape’s activity using a mCherry reporter.

**Fig. 1:**
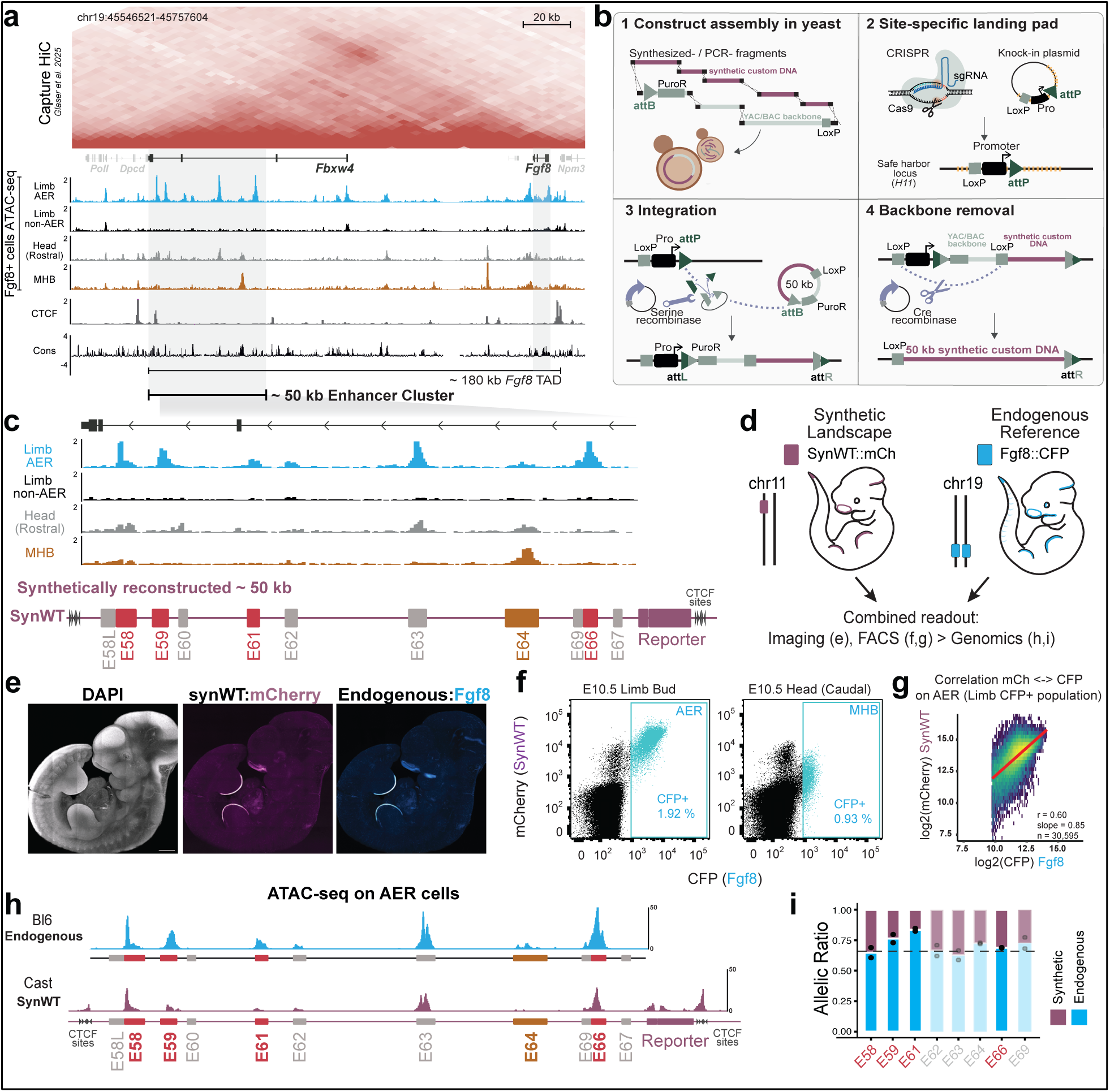
A synthetic *Fgf8* enhancer cluster autonomously recapitulates its endogenous activity *in vivo.* **(a)** The *Fgf8* regulatory landscape (chr19:45,546,521-45,757,604; mm10). Top: Capture-HiC from E10.5 wild-type forelimbs ^22^. Below: ATAC-seq from FACS-isolated populations of E10.5 *Fgf8*-P2A-CFP embryos - limb AER (CFP+, blue), limb non-AER (CFP−, black), rostral head (CFP+, blue) and MHB (CFP+, brown) (*manuscript in preparation*); CTCF ChIP-seq from E10.5 forelimb ^22^; and phyloP conservation (60-way vertebrates, UCSC). Grey shading marks the reconstructed ∼50 kb cluster and the *Fgf8* gene. **(b)** Generation of transgenic mice carrying synthetic landscapes. (1) Synthesized and PCR-derived fragments are assembled by homologous recombination in yeast into a YAC/BAC carrying the synthetic sequence (purple), a PhiC31 *attB* site, a puromycin-resistance cassette and the backbone (green). (2) A landing pad carrying an *attP* site and a promoter, flanked by LoxP sites, is knocked into the *H11* locus in mESCs by CRISPR-Cas9. (3) Serine-recombinase-mediated integration places the construct at the landing pad as a single copy; integrants are selected with puromycin. (4) Cre-mediated excision removes the promoter, selection cassette and backbone, leaving the synthetic landscape. **(c)** Enlargement of the reconstructed 50 kb cluster (top) and schematic of the *SynWT* construct (bottom): candidate AER enhancers in red (E58, E59, E61, E66), the MHB enhancer E64 in brown, remaining elements in grey, followed by the mouse *Fgf8* promoter driving mCherry. Grey triangles, flanking CTCF arrays. **(d)** Dual-reporter design. The synthetic landscape with its mCherry reporter is integrated hemizygously at *H11* (chromosome 11); the endogenous *Fgf8* locus (chromosome 19) is homozygously tagged with P2A-CFP, serving both as internal reference and as the basis for FACS isolation of signaling centers. Readouts: imaging (e), flow cytometry (f, g) and ATAC-seq (h, i). **(e)** Representative E10.5 transgenic embryo stained by HCR RNA-FISH for mCherry (*SynWT*, magenta) and endogenous *Fgf8* (cyan), with DAPI counterstain. Scale bar, 100 µm. **(f)** FACS of dissociated E10.5 tissues. Gates indicate CFP+ cells: 1.92% of limb bud cells (AER) and 0.93% of caudal head cells (MHB). **(g)** Per-cell correlation between mCherry (synthetic) and CFP (endogenous) fluorescence within the CFP+ AER population (Pearson *r* = 0.60, slope = 0.85, n = 30,595 cells). Red line linear fit. **(h)** ATAC-seq of CFP+ AER cells from (f, left), with reads assigned to the endogenous (C57BL/6-129, blue) or synthetic (*M. m. castaneus*, magenta) allele using strain-specific variants. Element colors as in (c). **(i)** Allelic ratio of ATAC-seq reads at each element (endogenous, blue; synthetic, magenta). Dashed line, expected ratio of 0.67 for two endogenous to one synthetic allele. Points, individual replicates; saturated bars mark candidate AER enhancers.

As a test bed to study regulatory landscapes we chose a 50kb interval within the 180 kb Fgf8 TAD, located in the introns of *Fbxw4* (Fig. 1a). *Fgf8* encodes a morphogen required for the development of multiple structures in the embryo, including the limbs, brain, face and tail ^17–19^. Cells carrying the synthetic landscape, additionally had the endogenous *Fgf8* gene tagged with CFP, to achieve a dual mCherry/CFP reporter system. We then derived transgenic embryos by aggregation and analyzed the activity of the reconstructed custom landscapes.

First, we performed high resolution imaging (HCR-RNA-FISH), where mCherry mRNA levels reflected the landscape’s activity and *Fgf8* mRNA levels were used to identify *Fgf8* expressing tissues and to account for slight differences in embryonic staging as morphogens display high expression dynamics. Second, we measured synthetic landscape activity at the protein level by mCherry signal in FACS-sorted Fgf8+ cell populations (based on CFP signal). Third, these CFP positive populations were also subjected to ATAC-seq assays to address the landscapes epigenetic signature.

With this experimental set up we first reconstructed a *Mus musculus castaneus* wild-type version of the chosen region derived from the *Fgf8* locus, called *SynWT* (Fig. 1b). This 50kb landscape contains 11 conserved putative CREs (E58L, E58, E59-E64, E66, E67, E69) and the human sequences of these elements have previously been shown in enhancer-reporter assays to drive activity in *Fgf8*-expressing cells in E10.5 embryos ^20^. Four of these CREs, E58, E59, E61 and E66, drove reporter activity in the mouse limb AER, and thus we treated their mouse counterparts as candidate AER enhancers. One CRE E64 was functionally shown to be required for *Fgf8* initiation in the MHB and four CREs (E62, E63, E64 and E69) displayed enhancer activities in the commissural plate, forebrain, optic stalk, kidney and tail at E10.5. Here, we used the same naming of the conserved elements (E) but slightly adapted their genomic annotations based on accessibility profiles in *Fgf8* expressing E10.5 embryonic cells derived from a Fgf8-P2A-CFP mouse line (Methods; Fig. 1a).

HCR-RNA-FISH imaging showed that the *SynWT* landscape largely recapitulated *Fgf8* expression patterns in E10.5 transgenic embryos. In these transgenic embryos, the *SynWT* mCherry reporter was confined to Fgf8-expressing cells, namely the limb AER, the nasal pit ectoderm, the tail bud, the commissural plate, the optic stalk, and the MHB (Fig. 1e, S2) with the exception of a small mCherry+ patch in the retina lacking *Fgf8* expression (Fig. S2). Collectively, this confirms that the *SynWT* construct at the safe-harbor locus autonomously retains the spatial fidelity of its enhancers.

We next quantified reporter output by FACS, which revealed that the synthetic landscape reproduces not only the spatial pattern but also the relative magnitude of native *Fgf8* expression across tissues. For example, CFP (native *Fgf8*) and mCherry (*SynWT*) signal were simultaneously higher in AER cells and lower at the MHB (Fig. 1f). In limb buds, 1-3% of cells were CFP+, consistent with the expected proportion of AER cells at E10.5 ^21^. Essentially all CFP+ cells were mCherry+ and the two signals correlated closely (Fig. 1g, r = 0.6, slope = 0.85). In the MHB cells, which we obtained by sorting the dissected caudal region of the head at E10.5, both CFP and mCherry were markedly lower than in the AER, and while most cells were double CFP+/mCherry+, some cells had mCherry at background-level (Fig. 1f, S2). In the rostral head we resolved two CFP+ populations: a CFP+/mCherry+ fraction corresponding to nasal pit ectoderm, commissural plate and optic stalk, and a CFP+/mCherry− fraction corresponding to branchial arch ectoderm - as expected, given that branchial arch enhancers could not be mapped to the reconstructed interval (Fig. S2) ^20^. We note that all sorting rounds from all tissues contained mCherry+/CFP- cell populations (Fig. 1f), which we identified as cells with high autofluorescence (mostly erythrocytes), observed at equivalent proportions in control tissues from Fgf8::CFP (lacking mCherry) animals.

In a next step we asked whether the synthetic landscape also recapitulates the chromatin state of the native locus. Because *SynWT* carries *castaneus* sequence, ATAC-seq reads from FACS-isolated populations were assigned to the synthetic or endogenous landscape. Accessibility patterns were nearly identical between endogenous and synthetic sequence, with the same elements open in each tissue (Fig. 1h). Allele-specific quantification using a novel probabilistic framework (Methods, *manuscript in preparation*) identified the expected 1:2 ratio (one synthetic vs. two endogenous alleles) across most elements, indicating equivalent accessibility; the AER enhancers E59 and E61 deviated from this ratio, showing slight reduced accessibility at the synthetic locus (Fig. 1i).

Together, these results establish that the *Fgf8* 50 kb enhancer cluster relocated to a neutral genomic position functions autonomously as a synthetic landscape, reproducing most of the chromatin accessibility, spatial activity and relative transcriptional output of its native context. This provides a quantitative baseline against which engineered landscape variants were compared.

### The transcriptional output of the Fgf8 synthetic landscape is robust to structural variation

The order and spacing of the eleven regulatory elements of the *Fgf8* cluster are highly conserved across amniotes (Fig. S3) suggesting that the arrangement itself is under selection, and therefore functionally important. We used our synthetic framework to ask how the arrangement of regulatory elements influences the transcriptional output of a landscape, by building *SynWT* variants in which element content, position or spacing was altered while all other features of the locus were kept constant.

We generated five landscape variants (Fig. 2a), all re-assembled from the *SynWT* BAC using PCR fragments with custom overlaps. On-target, single-copy and intact integration was verified by targeted Nanopore sequencing (Methods; Fig. S4). Two constructs alter element content: *SynAERDel*, in which all four candidate AER enhancers (E58, E59, E61, E66) were deleted, and *SynATACDel*, in which we deleted the four elements accessible in the AER, but not reported as AER enhancers (E62, E63, E64 and E69). We additionally deleted the candidate AER enhancer E61, as this enhancer was identified to be accessible in the AER, but does not display enhancer activity in the mouse. We note that the only MHB enhancer in the cluster (E64) is deleted in that construct. Three additional constructs preserve element content and copy number while altering position or spacing: *SynINV*, in which the entire landscape is inverted relative to the reporter; *SynConcatProx* and *SynConcatDist*, in which the candidate AER enhancers are concatenated into a single block placed either proximally or distally to the reporter, respectively, while the remainder of the landscape is retained. Reporter activity was quantified by two independent single-cell readouts (HCR-RNA FISH and FACS, Methods) (Fig.2b) as described for *SynWT* (Fig. 1).

**Fig. 2:**
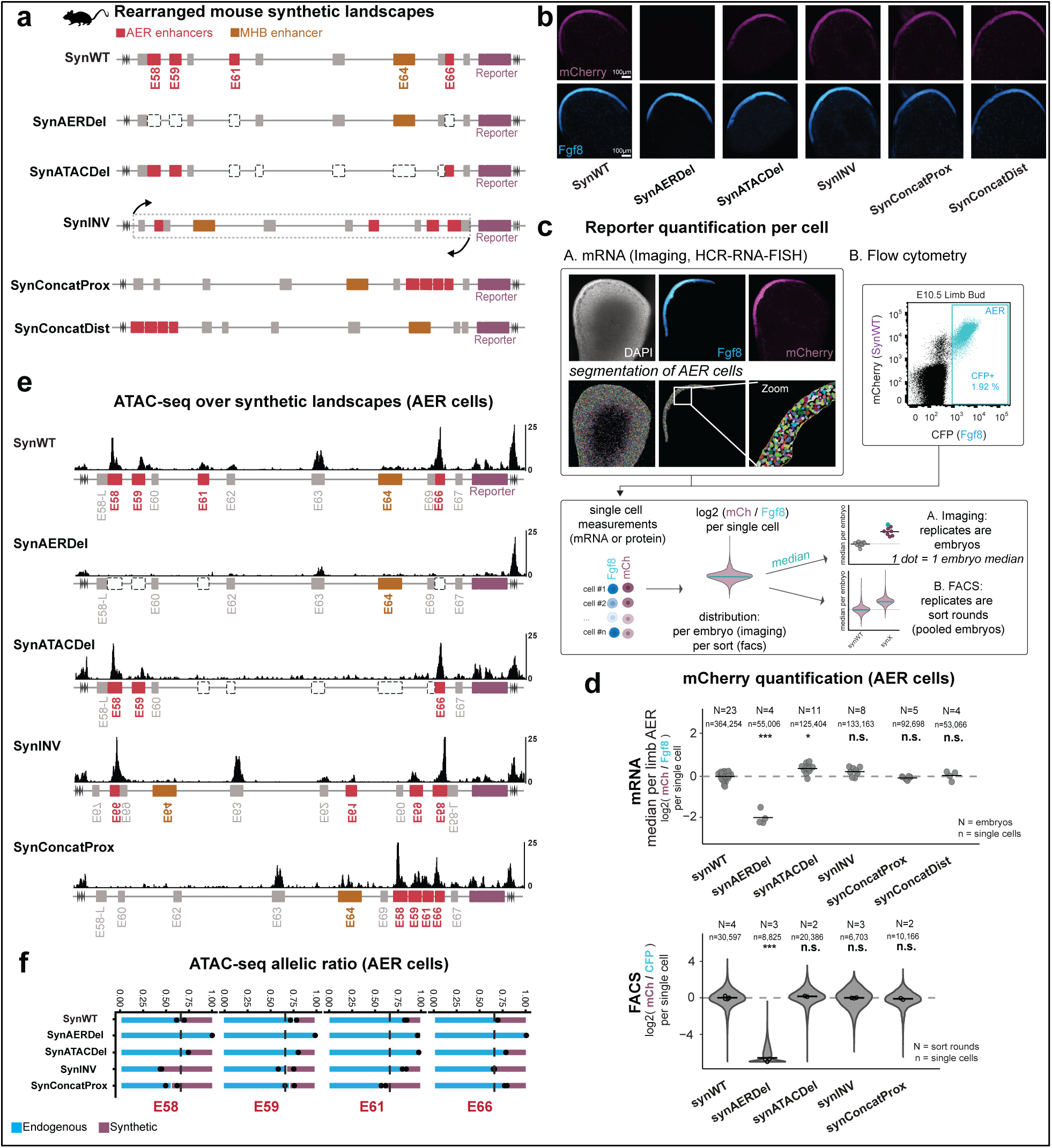
Reporter output is robust to rearrangements that preserve enhancer content. **(a)** Schematic of synthetic landscape variants. *SynWT* carries the eleven elements of the cluster in their native order, with candidate AER enhancers in red (E58, E59, E61, E66), the MHB enhancer E64 in brown, and remaining elements in grey; flanking CTCF arrays and the *Fgf8*-promoter-mCherry reporter (magenta) are indicated. *SynAERDel* lacks the four candidate AER enhancers. *SynATACDel* lacks five elements that are chromatin accessible regions in AER cells: E62, E63, E64 and E69, whose human ortholog sequences were functionally tested and did not drive AER activity (Marinic et al., 2013), and the mouse sequence of E61 which also is accessible but does not act as an enhancer (see Fig. 4). *SynINV* inverts the full landscape while leaving the reporter and the CTCF arrays in place. *SynConcatProx* and *SynConcatDistal* place the four candidate AER enhancers as a single concatenated block proximal or distal to the reporter, with the remaining landscape flanking (*SynConcatProx*) or in between (*SynConcatDistal)*. Dashed outlines mark deleted elements. **(b)** Representative HCR RNA-FISH of E10.5 forelimb buds for mCherry (synthetic landscape, magenta) and endogenous *Fgf8* (cyan). Scale bar: 100 µm. **(c)** mCherry reporter activity in E10.5 limb buds was measured by HCR RNA-FISH (mRNA levels; panel A) and by flow cytometry (fluorophore protein levels; panel B). AER cells were identified by DAPI and Fgf8 signal in RNA-FISH stainings and by CFP signal in FACS. mCherry was normalized to endogenous Fgf8 per cell (log2[mCh/Fgf8]) to control for embryo staging. Single-cell distributions are shown per biological replicate (Imaging replicates: points in panel d = median of each replicate representing an individual embryo limb; FACS replicates: sorting rounds from pooled limb buds). **(d)** Reporter quantification in AER cells. Top, mRNA: normalized per-embryo median; each point is one embryo. Bottom, FACS measurements: normalized single-cell distributions per sort round. Values are shown relative to median of all *SynWT* replicates]. N: number of embryos (mRNA) or sort rounds (FACS); n: number of single cells. P values are from Dunnett’s many-to-one comparison against *SynWT* on per-replicate median log2(mCherry/Fgf8) values, with batch as a blocking factor; padj are family-wise adjusted across all constructs tested *** padj < 0.00001 * padj < 0.05, n.s. not significant. **(e)** ATAC-seq tracks across the different synthetic landscapes displayed in (a). from FACS-isolated AER cells of transgenic mouse limb buds. Element schematics and colour code as in (a); deleted elements are outlined. **(f)** Quantification of allelic ratio of ATAC-seq reads assigned to the synthetic (purple) and endogenous (cyan) allele for each AER candidate enhancer. The dashed line marks the expected ratio of 0.67 for two endogenous alleles to one synthetic allele. Points show individual replicates.

Deletion of the four candidate AER enhancers (*SynAERDel*) abolished reporter activity entirely. mCherry was reduced to background level in both HCR-RNA-FISH and FACS (4.0-fold at the mRNA level [padj < 0.0001, n = 4 embryos] and 95.0-fold FACS [padj < 0.0001, n = 2 sorts]) (Fig. 2c,d, S5). This indicates that the cluster contains no further AER enhancers. Deleting the five accessible elements without AER enhancer activity (*SynATACDel*) had the opposite effect: reporter expression was not reduced, and instead increased modestly (1.2-fold at the mRNA level [padj = 0.03, n = 11 embryos], 1.1-fold by FACS [padj = 0.9, n = 2 sorts]) (Fig. 2c,d). These elements therefore contribute little to none detectable input to AER transcription. We next asked whether the positions of the elements, rather than their identity, contribute to transcriptional output. Inverting the entire landscape relative to the reporter (*SynINV*) did not alter reporter expression (1.1-fold increase at mRNA [padj = 0.5, n = 8 embryos], 1.0-fold at FACS [padj = 1.0, n = 2 sorts]) (Fig. 2c,d). Likewise, concatenating the candidate AER enhancers into a single block within an otherwise intact landscape, either proximally or distally to the reporter, left expression unchanged (*SynAERConcatProx*: 1.0-fold at mRNA level [padj = 0.9, n = 5 embryos], *SynAERConcatDist*: 1.1-fold increase at mRNA level [padj = 0.7, n = 4 embryos], 1.1-fold lower by FACS [padj = 0.9, n = 2 sorts]; (Fig. 2c,d)]. Thus, the landscape can tolerate a drastic reorganization of the order and orientation of elements. In addition to the AER, we quantified activity levels in the MHB across constructs by FACS. The results mirrored those in the AER: mCherry expression was abolished in the landscape missing the single essential MHB enhancer (*SynATACDel*, which lacks E64), while it was detected at comparable levels to *SynWT* in the other landscapes (*SynAERDel*, *SynINV*, *SynConcatProx* and *SynConcatDist*) (Fig. S6), suggesting that this tolerance is not limited to the AER.

To ask whether these transcriptional outcomes are accompanied by changes in chromatin state, we isolated CFP+ AER cells by FACS from embryos carrying each variant and performed ATAC-seq, assigning reads to the synthetic or endogenous landscape using the *M. m. castaneus* variants in the constructs (Fig. 2e). Deletion of the four AER enhancers (*SynAERdel*) did not only result in a loss at these positions but in reduced accessibility across the entire cluster, including the non-deleted elements (E62, E63, E64, E69), while the flanking CTCF sites remained accessible (Fig. 2e,f). The open state of the landscape in the AER is therefore established by the AER enhancers themselves rather than independently maintained at each element. Accordingly, deletion of elements that are accessible but inactive (*SynATACDel*) has no effect on the AER enhancers. Inverting the landscape or concatenating the AER enhancers preserved the accessibility of all elements, matching the unchanged transcriptional output of these constructs (Fig. 2e,f).

Together, these results indicate that the transcriptional output of this synthetic 50kb landscape is determined by the regulatory elements it contains rather than their positioning or the spacing. The deep conservation of synteny at this locus is therefore unlikely to reflect a requirement for the specific arrangement of its elements, but results from other factors or features not captured by the reporter output measured here.

### Evolutionary sequence divergence determines species-specific regulation

Given the extreme locus conservation of the region and our finding that the output of the *Fgf8* cluster is largely insensitive to the arrangement of its elements (see Fig. 2), we asked whether the sequence of these elements, rather than their organization, could drive differences in expression and thus be associated with functional differences between species. Given the importance of FGF8 in limb outgrowth, we hypothesized that the regulation of its expression might differ between species with different limb phenotypes ^23^. We used our framework to reconstruct the orthologous 50 kb cluster from three amniotes spanning a wide range of evolutionary distances and limb phenotypes: 1) humans with limbs similar to mice but much larger in size, 2) bats with their forelimbs massively elongated and adapted to wings and 3) snakes with no limbs. A comparison between the species (*Mus musculus*, *Homo sapiens*, *Carollia perspicillata* and *Pantherophis guttatus*) showed a highly conserved architecture of the cluster (Fig. 3a). The total size is comparable (mouse 48 kb, human ∼53 kb, bat ∼51 kb, snake ∼49 kb), the element order is collinear, and the relative spacing between elements is maintained (Fig. 3a). The corresponding sequences were synthesized and integrated at the same landing pad as described above, upstream of the same mouse *Fgf8* promoter and mCherry reporter (Fig. 3a, 1b). Each landscape is therefore assayed in an identical trans environment and genomic position, so that any difference in reporter output is attributable to the sequence of the landscape itself.

**Fig. 3:**
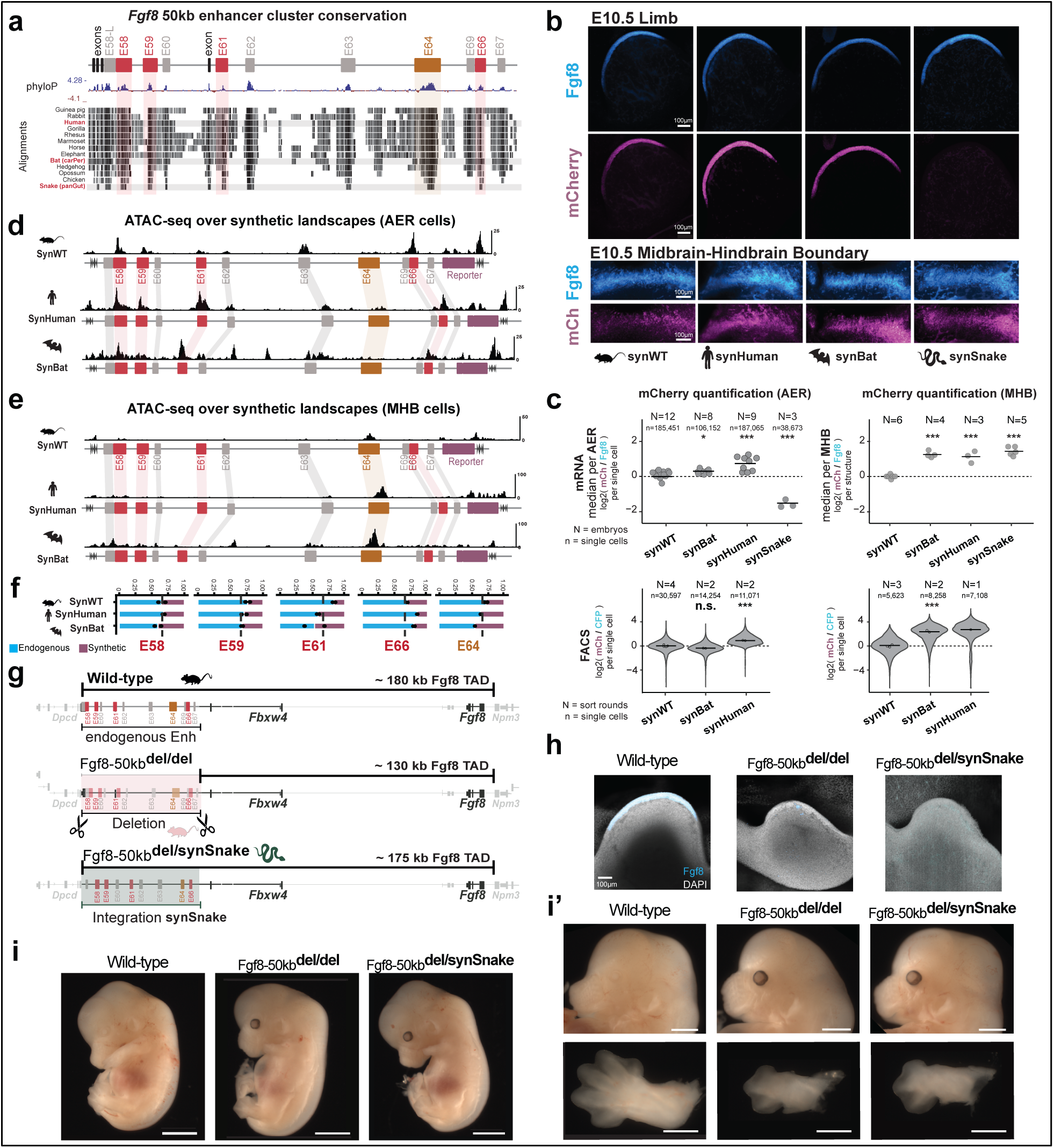
Evolutionary sequence divergence shifts landscape activity across signaling centers and alters limb morphology. **(a)** Conservation across the 50 kb *Fgf8* enhancer cluster. Top: regulatory elements of the landscape, with AER enhancers in red (E58, E59, E61, E66), the MHB enhancer E64 in brown and remaining elements in grey. *Fbxw4* exons are shown in black. Middle: phyloP conservation score from 60 vertebrates. Bottom: MultiZ/LAST alignments across species (Methods). Species used for landscape reconstruction are highlighted in red. **(b)** Representative images of HCR RNA-FISH staining in E10.5 embryos carrying the mouse, human, bat or snake reconstructed landscapes; Top, forelimb AER; bottom, midbrain–hindbrain boundary. HCR-RNA staining: *Fgf8* (cyan) and *mCherry* (magenta). Scale bars: 100 µm. **(c)** Reporter quantification in AER (left) and MHB (right) cells, measured as in Fig. 2c. Top, mRNA: per-embryo median log2(mCh/*Fgf8*); each point is one embryo. Bottom, FACS: single-cell distributions of log2(mCh/CFP) per sort round. Values are relative to *SynWT*. For the MHB HCR-RNA-FISH, quantifications were done on a maximum Z-projection spanning the MHB. N: embryos (mRNA) or sort rounds (FACS); n: single cells. P values are from Dunnett’s many-to-one comparison against *SynWT* on per-replicate median log2(mCherry/Fgf8) values, with batch as a blocking factor; padj are family-wise adjusted across all constructs tested *** padj < 0.00001 * padj < 0.05, n.s. not significant. **(d, e)** ATAC-seq tracks across the synthetic orthologous landscape from mouse, human and bat in FACS-isolated AER (d) and MHB (e) cells of E10.5 transgenic embryos. Shaded ribbons connect orthologous elements between species. **(f)** Allelic ratios of ATAC-seq reads assigned to the endogenous (cyan) and synthetic (magenta) alleles at candidate AER and MHB regulatory elements. Read assignment was performed using a probabilistic modified Salmon-based approach (see methods). The dashed line indicates the expected ratio of 0.67. Dots represent individual replicates. **(g)** Orthologous landscape replacement: At the endogenous *Fgf8* locus (Wild-type; top), the 50-kb cluster was homozygously deleted (*Fgf8-50kb^del/del^*; middle) and one allele was replaced with a synthetic orthologous landscape from snake (*Fgf8-50kb^del/synSnake^*; bottom). **(h)** Representative images of *Fgf8* HCR RNA-FISH staining (cyan), counterstained with DAPI in E10.5 embryonic limb buds of the three genotypes indicated in (g). Scale bar: 100 µm. **(i)** Whole E13.5 embryos of the three genotypes. Wild-type embryos are from CD1 background, thus the lack of eye pigmentation. Scale bars: 2 mm. **(iʹ)** Top: cranial region. Scale bars: 1 mm. Bottom: isolated forelimbs. Scale bars: 500 µm.

In the limb AER, the bat landscape drove reporter expression at levels similar to mouse (RNA-FISH: 1.3-fold increase [padj = 0.01, n=8 embryos]; FACS: 1.3-fold decrease [padj = 0.5, n = 2 sorts]), whereas the human landscape was consistently more active by both HCR-RNA-FISH and flow cytometry (RNA-FISH: 1.9-fold increase [padj < 0.0001, n = 9 embryos]; FACS: 1.9-fold increase [padj = 0.007, n = 2 sorts]) (Fig. 3b,c). In contrast, the snake sequence showed a complete loss of activity driving mCherry at background levels in the AER (Fig. 3b,c) (RNA-FISH: 5.2-fold reduction [padj < 0.0001, n = 4 embryos]). This was not a consequence of complete sequence loss since the orthologous AER enhancers are partially sequence-conserved in snake.

### Evolutionary sequence divergence shifts landscape activity between signaling centers

We next examined the midbrain-hindbrain boundary, a structure present in all four species in which FGF8, like in the AER, plays an essential role ^17^. Here the relationship between landscapes was markedly different: all three orthologous landscapes drove expression 2-3 fold above the mouse level. Bat (RNA-FISH: 2.4-fold increase [padj < 0.0001, n = 4 embryos]; FACS: 5.4-fold increase [ padj < 0.0001, n = 2 sorts]); Human (RNA-FISH: 2.2-fold increase [padj < 0.0001, n = 3 embryos]; FACS: 6.6-fold increase [n = 1 sort]); Snake (RNA-FISH: 2.7-fold increase [padj < 0.0001, n = 5 embryos]). The snake landscape showed the highest activity by HCR-RNA-FISH, and the human and bat landscapes likewise exceeded mouse by both HCR-RNA-FISH and flow cytometry (Fig. 3b,c).

The same snake landscape is therefore silent in the AER and highly active in the MHB. Because both measurements are made in the same embryos, from the same integrated construct, driving the same promoter, this difference cannot reflect construct integrity, position or copy number, and instead reflects a redistribution of regulatory output between signaling centers. Sequence divergence within a structurally conserved landscape can thus alter activity at one signaling center while maintaining - or even increasing - activity at another, providing a mechanism by which a pleiotropic locus can be modified tissue-specifically without compromising its other roles.

To investigate whether these differences in output are accompanied by variations in chromatin state, ATAC-seq was performed on AER and MHB cells that were isolated from embryos carrying mammalian landscapes. Overall, the human and bat landscapes reproduced the accessibility profile of the mouse cluster in both cell types, with the orthologous elements being accessible (Fig. 3d), indicating that these elements are recognized by the mouse trans environment. However, two elements departed from this pattern when quantified by allele-specific read assignment (Fig. 3f). E61 was substantially less accessible in the mouse landscape than in its human and bat orthologues, while E66 showed the opposite relationship. E61 is the element that is accessible yet transcriptionally inert in the mouse AER. (Fig. 2, Fig. 4); its greater accessibility in human therefore identifies it as a candidate for the increased human AER output. In the MHB, all three assessed mammalian landscapes displayed equivalent accessibility at the E64 orthologous enhancer, consistent with its high conservation across vertebrates (Fig. 3e, f).

**Fig. 4:**
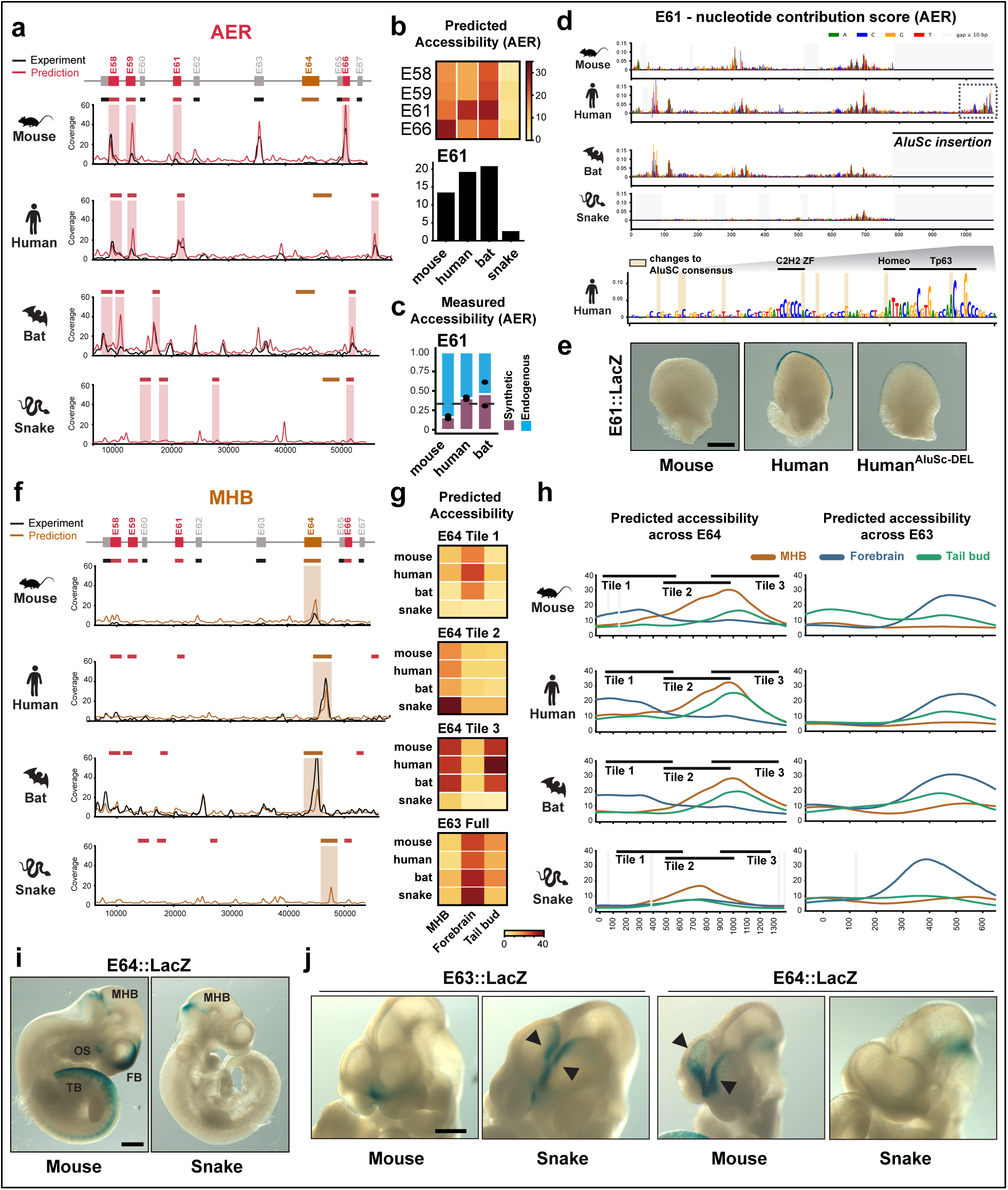
Sequence models localize evolutionary changes in landscape activity to individual elements and variants. **(a, f)** Computationally predicted (red, brown) and experimentally measured (black) chromatin accessibility (ATAC-seq read depth) in AER (a) and MHB (f) cells across the synthetic constructs from orthologous landscape in mouse, human, bat and snake. Accessibility predictions were generated with a cell-type specific convolutional neural network trained on CFP-sorted (Fig1a) and control ATAC-seq data (*manuscript in preparation*). Candidate AER enhancers are indicated in red and MHB enhancer in brown. **(b)** Mean predicted AER chromatin accessibility scores (ATAC-seq read depth) for each candidate AER enhancer across the four orthologous landscapes. Predictions were generated for 500 bp windows with a step size of 5 bp and averaged across the span of each candidate enhancer. Below, predicted accessibility at E61 in each species. **(c)** Measured chromatin accessibility at E61 in AER cells, expressed as the allelic ratio of ATAC-seq reads assigned to the synthetic (magenta) and endogenous (cyan) landscapes, as in Fig. 3f. **(d)** Nucleotide contribution scores from the AER model across the E61 orthologues of the four species. Bases are colored by identity; gaps >10 bp in the cross-species alignment are shown in grey. The dashed box marks the region within the AluSc insertion present in the human sequence that carries high AER attribution scores. Below, enlargement of the boxed region showing three high-scoring motifs within a 60 bp window, corresponding to C2H2 zinc-finger (Sp), homeodomain and Tp63 binding motifs. Yellow shading marks nucleotides that differ from the ancestral AluSc consensus. **(e)** LacZ staining of E10.5 forelimb buds carrying *E61::LacZ* reporters knocked in at *H11*: mouse E61, human E61, and human E61 lacking the AluSc-derived sequence. Scale bar: 100 µm. **(g)** Mean predicted chromatin accessibility scores (ATAC-seq read depth) for three partially overlapping 500 bp sub-regions of E64 (Tiles 1–3; positions indicated in (**h**) and for the full E63 element, using models trained on MHB, forebrain and tail bud accessibility, in each species (scale 0–40). **(h)** Predicted chromatin accessibility (ATAC-seq read depth) across E64 (left) and E63 (right) for each species, from the MHB (brown), forebrain (blue) and tail bud (green) models. Bars above the E64 profiles indicate the positions of Tiles 1–3. Predictions were generated for 500 bp windows with a step size of 5 bp. **(i)** LacZ staining of E10.5 embryos carrying *E64::LacZ* reporters from mouse (left) and snake (right). MHB, midbrain-hindbrain boundary; OS, optic stalk; FB, forebrain; TB, tail bud. Scale bar: 500 µm. **(j)** Cranial region of E10.5 embryos carrying *E64::LacZ* or *E63::LacZ* reporters from mouse (left pair) and snake (right pair). Arrowheads mark the forebrain LacZ domain driven by E64 in mouse and by E63 in snake. Scale bar: 500 µm.

Together, these results show that orthologous regulatory landscapes with conserved architecture and comparable element content can nonetheless differ substantially in transcriptional output, and that these differences are tissue-specific. The framework is therefore sensitive enough to resolve evolutionary changes in regulatory activity in the absence of any rearrangement of the locus.

### Sequence replacement at endogenous locus recapitulates species-specific regulation

To determine the contribution of the native 50 kb cluster to *Fgf8* to regulation and organogenesis, we deleted the cluster homozygously in mESCs by CRISPR and generated embryos by tetraploid aggregation (Fig. 3g). Embryos recovered at E10.5 and E13.5 showed a defined set of malformations corresponding precisely to the structures that lost *Fgf8* expression. Absence of FGF8 from the AER was accompanied by severe growth defects of the limb bud (Fig. 3h,i,i’, S7). Likewise, loss of FGF8 from the midbrain-hindbrain boundary, resulted in lack of MHB formation and brain malformation (Fig. 3i,i’). Expression in the branchial arch ectoderm was unaffected, consistent with the absence of branchial arch enhancers from this interval (Fig. S7). The 50 kb cluster is therefore necessary for *Fgf8* expression at a specific subset of its domains. These results extend previous findings from a larger deletion spanning the region ^20^.

We then adapted the framework to replace the endogenous cluster. A modified landing pad was inserted at the deletion junction, omitting the CTCF arrays used at the safe harbor locus. The snake cluster was integrated without a reporter as a direct 50 kb substitution (Fig. 3g) resulting in a hemizygous snake/mouse chimera at the *Fgf8* locus. Despite more than 300 million years of divergence, the snake landscape restored midbrain and hindbrain patterning, which rely on *Fgf8* expression at the midbrain–hindbrain boundary (Fig. 3i,i’). The limb, by contrast, was indistinguishable from the deletion: *Fgf8* expression was not restored in the AER and limb outgrowth failed (Fig. 3i,i’). The same integrated construct therefore rescues one FGF8-dependent structure and not the other at the endogenous locus *in vivo*. These results fully recapitulate the transgenic reporter assays at the safe-harbor locus. Reporter output in our framework therefore anticipates the developmental consequence of landscape substitution, and the loss of AER activity in the snake landscape is sufficient, on its own, to account for the limb phenotype.

### Deep learning models predict functional changes in enhancer accessibility across evolution

To identify the sequence changes responsible for the activity differences between landscapes, we applied sequence-to-function models we developed for embryonic signaling centers (Methods) (*manuscript in preparation*). Briefly, these are convolutional neural networks that take DNA sequence as their only input and predict quantitative chromatin accessibility for a given cell type, trained on ATAC-seq from FACS-purified *Fgf8*+ populations from the developing mouse embryo at E10.5 -the same signaling centers assayed here. Predictions are made over 500 bp windows and depend exclusively on the sequence contained within them: the model has no access to the surrounding locus, to the position of an element within the landscape, or to any trans information. Nucleotide contribution scores derived from the models localize the sub-sequences driving each prediction, allowing candidate motifs to be nominated directly. Architecture, training and benchmarking will be described in a manuscript in preparation. Our synthetic landscapes provide a stringent test of these models, since neither rearranged mouse landscapes nor non-mouse orthologous sequences are represented in the training data.

The AER-trained model was able to predict the accessibility of almost all enhancers in the mouse deletions and rearrangements (Fig. S8). Perhaps expectedly, as the model’s context window is 500bp wide, it was not able identify the indirect effects of deleting the AER enhancers on reducing accessibility across the whole locus (Fig. 2e,f). Among the orthologous clusters, the model correctly predicted all of the human and bat enhancers despite sequence divergence, and a near full decrease in accessibility over all the snake AER enhancer regions (Fig 4a,b). The model also indicated accessibility differences at the mammalian enhancers, including increased accessibility at the human and bat E61, which we experimentally confirmed (Fig. 4b,c). The models therefore recovered several species-level differences in regulatory potential from sequence alone, despite only having seen sequences from the mouse genome during training.

We then derived motif contribution scores for each of the predicted AER enhancers and compared these scores across different species. The motif contribution patterns for enhancers E58, E59 and E66 are rather similar in mammals and clearly different in snakes, which is consistent with the loss of predicted accessibility in these animals (Fig. S9). We then further examined enhancer E61, which was markedly more accessible in the human and bat landscapes in comparison to mouse (Fig. 4b-d). Nucleotide contribution scores revealed three high-scoring distinctive motifs in the human E61, which were absent in other species (Fig.4d). These correspond to a zinc-finger, a homeobox and a basic helix-loop-helix motif, all occurring within a 60bp window, and matching key transcription factors known to be important in the AER (Sp6/8, Dlx5/6 and Tp63) ^24–27^. Interestingly, these motifs are part of an AluSc element insertion specific to the catarrhine lineage (Old World monkeys and apes), and arise from sequence changes acquired after insertion rather than from the ancestral AluSc consensus (Fig. 4d). In order to test whether these accessibility differences actually leads to changes in enhancer activity, we employed a LacZ reporter assay. The human E61 sequence shows strong, reproducible activity in the AER (Fig. 4e). In contrast, the mouse sequence shows no activity. Removal of the AluSc-derived sequence in human E61 nearly abolished activity in the human sequence indicating that this sequence is necessary for the human E61 enhancer function (Fig. 4e).

Next, we applied the MHB-trained model to our constructs. The model predict accessibility in the only MHB-specific enhancer in the 50kb cluster across all four species (E64) (Fig. 4f) ^17^.. This contrasts with the AER-trained model predicting loss of accessibility over all AER enhancers specifically in snake, indicating that our mouse signaling-center models can detect evolutionary accessibility changes in distantly related vertebrates at highly-conserved enhancers. In mice, this enhancer drives expression in the MHB, the tail and the forebrain (Fig 4i) ^17,28^. To ask whether these activities are separable within the element, we partitioned the enhancer into three consecutive, partially overlapping 500bp regions (tiles 1–3) and generated predictions with three models trained on ATAC-seq from the MHB, forebrain and tail bud, respectively (Fig. 4g,h). Our forebrain model predicted high accessibility for all three mammals in tile 1, and no accessibility for snake across tiles (Fig. 4g,i). The tail bud model also scored high accessibility specifically for all three mammals, but in this case in tile 3 (Fig. 4g,j). The MHB-trained model predicted high activity for all three mammals in tile 3, while the high activity for snake was confined to tile 2 (Fig. 4g,h). The MHB predictions for mammals closely track the sub-regions of the enhancer previously mapped to be required for MHB enhancer activity in mouse (Fig. S10) ^28^. Nucleotide-contribution scores derived from our MHB model predictions correctly identify motifs suggested to mediate the function of the 37bp region in mammals (Tcf7 and Sox2/En1), and identify a series of other discrete motifs that are possibly involved in the MHB activity of this enhancer (Fig. S10). In parallel, the model suggests that the snake enhancer relies on a set of partially distinct motifs, present at the tile 2 region in that species (Fig. S10). Remarkably, testing the full E64 from mouse and snake *in vivo* reproduced our three models’ predictions: the snake element was active strictly at the MHB, while the mouse reproduced the triple forebrain, MHB and tail bud activity previously reported, plus with a newly identified optic stalk domain (Fig. 4i) ^28^. These findings indicate that the tissue specificities of this enhancer are encoded in distinct sub-regions that have diverged between species. Finally, while scanning the entire enhancer cluster with our models, we identified a predicted gain of forebrain accessibility in the E63 orthologous enhancer in snake in comparison to mammals (Fig. 4g,h, S10). Testing mouse and snake E63 orthologs in a reporter assay showed that snake E63 gained regulatory activity in an expanded forebrain domain in comparison to mouse, perhaps as a compensation for the loss of E64 activity in that region (Fig. 4j).

In conclusion, deep learning models based on ATAC-seq training data are able to predict cell type specific enhancer accessibility differences across species, serving as a proxy to identify sequence changes that alter enhancer activity across evolution. Together, these results show that sequence models trained on signaling-center accessibility in mouse can localize evolutionary changes in landscape activity across species to individual elements and, within them, to individual variants. For the sequences tested here, model predictions were confirmed *in vivo*, identifying an AluSc-derived insertion as the basis of a primate-specific gain of AER enhancer activity, and a shift in sub-element specificity underlying the altered MHB activity of the snake landscape. Nucleotide contribution scores identify potential TF binding sites and regions of similarity and difference within enhancer sequences across divergent species and identify evolutionary mechanisms of gene regulatory change.

## Discussion

Much of the phenotypic diversity across vertebrates is thought to arise from mutations in cis-regulatory regions rather than protein-coding genes ^11,29^. Single enhancer variants have been linked to complex phenotypes, such as armored bones in stickleback ^30^, lactase persistence in humans ^31^, or wing pigmentation spots in *Drosophila* ^32^, but such cases remain exceptions. This is likely due to the finding that single enhancers usually do not work isolated but together with other factors. Their effect is buffered by other components within a regulatory domain, including redundancy and cooperativity between enhancers. The technologies described here allow such interdependencies to be interrogated systematically *in vivo*: entire domains are assembled from synthetic or PCR-generated fragments by yeast homologous recombination ^15^ which allows for high flexibility of construct design. We adapted previous protocols for PhiC31-Integrase based site-directed integration of large payloads ^33^ followed by ES cell aggregation for efficient generation of transgenic mice. Our results demonstrate the feasibility of this approach to interrogate regulatory landscapes in an *in vivo* setting.

Even highly divergent genomes retain synteny across large regions containing conserved genes and their regulatory domains. These regions often harbor clusters of developmental long-range enhancers, termed genomic regulatory blocks ^5^ which often coincide with topologically associating domains (TADs) ^34^ revealing a regulatory architecture conserved over hundreds of millions of years. Furthermore, regulatory elements can even be conserved in position when their sequence is not ^35^ implying that not only the sequence of an specific enhancer is important, but also their positioning within a regulatory domain. Surprisingly, the *Fgf8* enhancer cluster proved highly robust to rearrangements: the spacing and position of individual enhancers did not affect overall output. However, subtle effects on timing or cell-type specificity may escape our detection. Alternatively, the conserved arrangement may reflect the location of the cluster within the introns of the neighboring housekeeping gene *Fbxw4*, where any rearrangement would disrupt the gene’s exons and be selected against.

In contrast, sequence differences emerged as the main drivers of regulatory diversity. The human and, to a lesser degree, the bat landscape drove higher AER expression than the mouse sequence, whereas the snake landscape had lost AER activity entirely. Notably, the MHB enhancer E64 was active in all species, confining the activity loss in snake to the AER enhancers. In contrast to the AER enhancers, which displayed unique cell-type activity, the E64 element is pleiotropic. Applying our cell-type specific models showed that the accessibility within pleiotropic elements can be mapped to distinct sub-regions (Fig. 4g-i). We validated these predictions, showing that the snake orthologue retained MHB activity while having lost the forebrain and tail activities present in the mouse element, indicating that the tissue-specific modules of this deeply conserved enhancer have diverged independently of one another. Cross-species transgenesis had previously suggested a modular regulatory logic of E64 in vertebrates ^28^. As shown here, cell-type-specific deep learning models now allow dissecting the sequence changes underlying the evolution of modular, pleiotropic enhancers. Furthermore, we could not only identify loss of regulatory activity, but also reallocation to another enhancer within the landscape, as shown for the forebrain activity of E63 in snakes (Fig. 4j), an example of compensatory evolution.

Snakes lost functional limbs gradually, with fully legless species appearing roughly 85 million years ago. This loss has been associated with degeneration of limb regulatory sequences, most prominently the ZRS enhancer of Shh ^36^, and with sequence divergence at other limb enhancers ^37^. Such elements are not simply lost: snake genomes retain orthologues of mammalian limb enhancers, in some cases with activity preserved in other tissues ^38^, and conserved cores remain identifiable, as we find for the Fgf8 AER enhancers (Fig. 3). It is currently not clear if these remaining degenerate sequences at the *Fgf8* locus are still functionally relevant in other tissues, as enhancers or other class of regulatory elements. Replacing the mouse cluster with its snake counterpart produced a limb reduction phenocopying deletion of the cluster, confirming that reporter activity at a neutral locus predicts the behavior of the same sequence at its endogenous position (Fig. 3). Unlike the ZRS, which acts specifically in the limb, the *Fgf8* cluster regulates several signaling centers, and the snake landscape has lost regulatory capacity selectively, retaining brain activity. Whether the loss of AER Fgf8 expression contributed to limb loss or followed it remains open.

Our data illustrates how a regulatory landscape is modulated in evolution. Rather than altering the landscape as a whole or the position of its enhancers, individual enhancer sequences change, increasing activity, as for human E61, or decreasing it, as for the snake AER enhancers. Our machine learning approach was able to identify causative changes in sequence, as verified by LacZ assays. Sequence changes result in shifts of activity and specificity as shown for the MHB enhancer which carries sequences for activity in the forebrain, tail and MHB in mice, but only MHB activity in the snake. Such changes can also be driven by TEs, as shown for the here identified AluSc element. In this case, the cis-regulatory activity emerged following genomic insertion through mutation of the TE sequence and the acquisition of new TF binding sites. Such events are likely to be frequent and have been reported for other developmental enhancers ^39,40^ and TEs are considered a continuous source of novel regulatory elements throughout mammalian evolution ^41^.

Together, these results provide fundamental insights into how regulatory landscapes are modulated over evolutionary time. While the overall structure and composition of these domains appear to remain relatively unchanged, individual sequence changes initially cause minor alterations in activity, which can eventually lead to more significant changes in gene expression and, ultimately, phenotype. The system’s redundancy, with multiple enhancers active in the same cell type, buffers the impact of individual gain or loss of activity induced by sequence changes to a large degree, giving the entire system high robustness and flexibility.

## Author Contributions

GRC and AR conceived the project in the laboratory of SM; GZ, GRC and AR performed all experimental work and analyzed the data; GRC and AR directly supervised GZ; NA and HO performed the deep-learning computational predictions in the laboratory of MV; AAM carried out allelic-ratio quantification; DMI and AM established yeast-based BAC assembly workflow; PK organized the establishment of the embryo microinjection protocol; NB organized the establishment of the Nanopore targeted sequencing protocol; SH performed evolutionary analyses; GRC, SM and AR prepared the figures and wrote the manuscript with input from all authors

## Acknowledgments

We thank Ute Fischer, Asita Stiege and Andrea König for their invaluable research and technical support; Dr. Jef Boeke (NYU) for donation of the pLM1050 BAC/YAC backbone used to assemble our synthetic landscapes. Sandra Moreu (Laboratory of Marian Ros, IBBTEC/Spain) for assistance with BAC assembly; Sven Klages for Nanopore data pre-processing. We are grateful to the MPIMG facilities, especially the FACS, transgenic-mouse and imaging facilities. We particularly thank René Buschow for help with the imaging pipeline and Melanie Piedavent-Salomon and Adeline Dehlinger for undertaking additional work to support the project. We also thank the visiting students Lucie Muller, Nina Taudien and Brittany Melvin for experimental assistance. Finally, we thank Bai-Wei Lo for helpful discussions regarding evolutionary aspects of the study.

## Funding

This work was supported by a European Research Council (ERC) Advanced Grant GenRevo (101054341) to Stefan Mundlos. Work in the Ibrahim Lab is supported by an ERC Starting Grant SYNREG (101076709).

## Data and Code Availability

All sequencing data will be deposited in the Gene Expression Omnibus and available upon publication, as well as source data underlying all quantitative panels provided with this manuscript. Likewise, the workflows for ATAC-seq processing, the arivis and FIJI/ImageJ pipelines for image segmentation and quantification, and the R scripts used for statistical analysis and figure generation will be made openly available upon publication.

## Materials and Methods

### Experimental design, ethics and reporting

All animal procedures were conducted as approved by the local authorities (LAGeSo Berlin) under license numbers G0098/23 and G0176/19. The experiments were not randomized. No statistical method was used to predetermine sample size. Investigators were not blinded to allocation during experiments or to genotype during embryo harvesting, as embryo collection and downstream processing required knowledge of the genotype at hand. Image acquisition was performed using identical parameters for all genotypes within a batch, and reporter ratios were computed by script without manual selection of cells or regions, so that the quantitative readouts reported here were not subject to operator judgement of genotype.

Genomic DNA from bats (*Carollia perspicillata*) was obtained from samples previously collected for ^42^, derived from captive colonies maintained at the Papiliorama zoo (Kerzers, Switzerland) and at the Institute for Cell Biology and Neuroscience, Goethe University Frankfurt am Main (keeping permit issued by RP Darmstadt). Animals were culled for population management or for unrelated tissue collection without further experimental manipulation (§ 4 Abs. 3 TierSchG); no animals were killed for the purposes of this study. Full details of sample collection are described in ^42^.

Genomic DNA from corn snakes (*Pantherophis guttatus*) were obtained as a generous donation from the Tzika Lab (University of Geneva). No animals were killed for the purposes of this study. Corn snakes were housed and bred at the LANE animal facility running under veterinary cantonal permit no. 1008. Sampling was performed under the experimentation permit GE366A/36450 approved by the Geneva cantonal veterinary authority.

### Locus selection and *Fgf8*-reporter allele

A model regulatory landscape was selected according to the following criteria: (i) a size amenable to efficient synthesis with current technologies, estimated at 30–100 kb; (ii) the presence of enhancers previously characterized *in vivo* and active in different tissues within the same developmental window; (iii) activity in cell types accessible to imaging and to isolation by FACS; (iv) cell populations sufficiently abundant for genomic readouts; (v) relevance to morphogenesis; and (vi) conservation across vertebrates, permitting orthologous sequence variants to be identified and tested. The *Fgf8* regulatory landscape satisfied all six criteria.

The interval selected for building the *SynWT* construct and used throughout spans 48,182 bp (chr19:45,578,241–45,626,423, mm10), lies within the introns of *Fbxw4* approximately 120 kb upstream of the *Fgf8* promoter, and falls within the ∼180 kb *Fgf8* TAD. It was defined from chromatin accessibility maps of FACS-isolated signaling centers together with published enhancer annotations ^20,28^ (*Manuscript in preparation*), with boundaries placed manually based on the ATAC-seq tracks, and contains eleven conserved elements accessible in at least one signaling center.

The *Fgf8*-P2A-CFP allele carries a P2A-CFP cassette inserted in frame immediately upstream of the *Fgf8* stop codon, so that CFP is released co-translationally from the FGF8 polypeptide and marks *Fgf8*-expressing cells. The allele was generated by CRISPR-mediated knock-in in mESCs; homozygous animals have been assessed up to E13.5 and are morphologically indistinguishable from wild type. A full description is part of a manuscript currently in preparation. Briefly, CFP fluorescence was used to isolate *Fgf8*-expressing populations from E10.5 embryos by FACS: limb AER (CFP+) and surrounding limb ectoderm (CFP−) and midbrain-hindbrain boundary. ATAC-seq libraries from these populations were used here to annotate the accessible elements of the landscape and their cell-type specificity, and provide the training data for the sequence-to-accessibility models. The same allele serves as the internal reference of the dual-reporter system (see “Statistical analysis of single-cell reporter output (AER)” and “FACS data analysis”).

### Construct design and assembly

Synthetic regulatory landscapes were assembled as BAC/YAC shuttle vectors (hereafter BACs) by yeast homologous recombination from linear synthetic DNA and purified PCR or restriction-digest fragments, using a protocol adapted from previous studies ^15,43^. A detailed schematic of the assembly strategy is provided in Fig. S1.

Each BAC comprised five components: (1) a BAC/YAC shuttle backbone (pLM1050, donation from Dr. Jef Boeke), carrying a bacterial origin of replication and a yeast centromere and autonomously replicating sequence; (2) a *HIS3* cassette for selection of assembled clones in yeast; (3) a cassette carrying a ΦC31 *attB* site for integration into the landing pad in mESCs and a puromycin-resistance gene for selection of integrants; (4) [N] overlapping PCR fragments of 3–10 kb spanning the regulatory landscape; and (5) for reporter constructs, an mCherry coding sequence with SV40 polyadenylation signal fused to the full mouse *Fgf8* promoter (3.66 kb; chr19:45,742,721-45,746,378, mm10). Adjacent fragments shared 100-300 bp of terminal homology, introduced through primer overhangs, which directed their order during assembly. The complete set of constructs is listed in Table S3 and all primers in Table S2.

### Fragment design and amplification

For the initial mouse construct (*SynWT*), overlapping fragments spanning the ∼50 kb *Fgf8* enhancer cluster were amplified from *Mus musculus castaneus* genomic DNA. *M. m. castaneus* was chosen because its sequence divergence from the C57BL/6-129 background of our mESC line permits unambiguous assignment of sequencing reads to the synthetic or endogenous locus in downstream genomic assays. Orthologous landscapes were assembled using the same strategy. Templates were: for human, BAC clone RP11-765O11 from the RPCI-11 library, which spans the *FGF8* locus; for bat, genomic DNA from *Carollia perspicillata*; and for snake, genomic DNA from *Pantherophis guttatus*. Primers were designed against hg38, carPer2 and panGut3 genome assemblies, and the boundaries of each orthologous landscape were defined as described in the section “*Interspecies sequence alignments*”.

Synthetic mouse landscapes carrying structural variants were generated by altering the terminal homology carried by each primer pair, so that fragments recombined with non-adjacent partners and either assembled in an order different from the native landscape. This allowed deletion of individual elements in combination; inversion of the entire landscape and exchange of element positions without altering the sequence of the elements themselves (Fig. S1, Table S3).

All regulatory-landscape fragments were amplified with PrimeSTAR GXL DNA Polymerase (TaKaRa #R050A) according to the manufacturer’s instructions and resolved on 1% agarose gels. Products yielding a single band were purified directly; those with additional bands were gel-extracted. Both used the NucleoSpin Gel and PCR Clean-up kit (Macherey-Nagel #740609.50). Backbone, linker and reporter fragments were either amplified in the same way or released from plasmids by restriction digestion (Table S2).

### Yeast assembly

Purified fragments were pooled at 100 fmol each and transformed into *Saccharomyces cerevisiae* BY4741 by the lithium acetate method, as previously described ^15,43^. Transformants were selected on selection medium at 30 °C. 24-48 colonies per assembly were picked and screened by colony PCR across selected junctions (primers in Table S2), and positive clones were grown overnight at 30 °C in selective medium. Plasmid DNA was recovered using Zymoprep Yeast Plasmid Miniprep I (Zymo Research #D2001).

### Transfer to *E. coli* and sequence verification

Purified BACs were electroporated into ElectroMAX DH10B cells (ThermoFisher #18290015). Single colonies were grown in 5 ml LB containing kanamycin (20 µg/ml) at 30 °C, and BACs were isolated by miniprep and screened by restriction digestion. Clones passing restriction screening were verified by whole-plasmid Oxford Nanopore sequencing (Plasmidsaurus). Clones were accepted if they showed no structural differences from the design (no rearrangements, no fragment loss or duplication, and intact junctions). Verified clones were stored at −80 °C as glycerol stocks. For delivery into mESCs, verified clones were grown in 200 ml LB with kanamycin at 30 °C and purified using the NucleoBond Xtra Midi kit (Macherey-Nagel #40410.50).

### mESC culture

Mouse G4 ESCs (XY, 129S6/SvEvTac x C57BL/6Ncr F1 hybrid) ^44^were grown as described previously on CD1 feeders (mitomycin-inactivated CD1 mouse embryonic fibroblast feeder monolayer) on gelatinised dishes at 37°C, 7.5% CO2 ^45^. All mESCs were cultured in mESC medium containing knockout DMEM with 4.5 mg/ml glucose and sodium pyruvate (Gibco, #10829018) supplemented with 15% FCS (PAN-Seratech, #2602P122011), 10 mM Glutamine (Biochrom, #K0302), 1x penicillin/streptomycin (Biochrom, #A2213B), 1x non-essential amino acids (Gibco, #11140050), 1x nucleosides (Sigma, #ES008D), 0.1 mM beta-Mercaptoethanol (Sigma, #805740) and 1000 U/ml LIF (Millipore, #ESG1106). Medium was changed every day while mESCs were split every 2-3 days. For cryopreservation, mESCs were frozen at one million cells per cryovial in mESC medium containing 20% FCS and 10% DMSO (Sigma, #D2650). mESCs and feeder cells were regularly tested for Mycoplasma contamination (Lonza, MycoAlert detection kit).

### CRISPR–Cas9 genome editing in mESCs

All genome editing in mESCs was performed as described previously, with modifications ^45,46^. Transfection was performed using FuGENE (Promega, #E5911) on 300,000 cells seeded the day before. Per transfection, 8 μg of each CRISPR construct carrying the sgRNA of interest was used, delivered through the pX459 vector, together with 4 μg of the homology-directed repair construct for knock-in experiments. Deletion experiments were performed with sgRNAs alone, without a repair template. After 24 h, cells were split onto DR4 puromycin-resistant feeders and selected with puromycin for 2 days. Resistant clones were picked into 96-well plates on CD1 feeders and genotyped by PCR. Positive clones were expanded and their genotypes confirmed by Sanger sequencing of the PCR products; clones were carried forward only if the intended modification could be verified. Repair constructs were assembled by Gibson cloning, joining the knock-in DNA to homology arms targeting the relevant locus. sgRNA sequences, the mm10 coordinates of all homology arms, and genotyping primers for all CRISPR genome editing experiments are listed in Table S4.

### Landing pad design

To integrate assembled BACs in a targeted manner and at single copy, we designed a landing pad-based strategy (Fig. 1, S1). The landing pad comprises, in 5ʹ -> 3ʹ order: a loxP site, a loxP511 site, the *hPGK* promoter and a PhiC31 attP site. BAC payloads integrate at the attP site. The *hPGK* promoter drives the promoterless antibiotic resistance gene (puromycin) carried on the BAC backbone, so that resistance is conferred only upon correct integration. The two heterotypic lox sites allow subsequent Cre-mediated removal of the BAC backbone after selection. Two versions of this landing pad were used, differing only in the presence of flanking CTCF sites. The reasons for including or omitting them differ between the two experimental systems and are given in the respective sections below.

### Landing pad knock-in at the *H11* safe-harbour locus (reporter lines)

To measure the transcriptional output of synthetic regulatory landscapes in a neutral chromatin context, decoupled from the endogenous *Fgf8* locus, reporter BACs were integrated at the *H11* safe-harbour locus, chosen for its routine use in mouse *in vivo* reporter assays ^47^. For these lines, the landing pad was flanked by five tandem CTCF sites at each end, ten in total, of which nine were taken from the *Epha4*–*Pax3* locus and one from the *Sox9*–*Kcnj2* boundary, selected as sites with functional *in vivo* evidence ^48,49^. The insulators serve to shield the inserted regulatory landscape from the surrounding chromatin at *H11*, so that reporter output reflects the designed landscape rather than the integration site.

### Enhancer cluster deletion and landing pad knock-in at the endogenous *Fgf8* locus (landscape-replacement lines)

To test whether a synthetic regulatory landscape can functionally substitute for the endogenous one in its native position, we replaced the *Fgf8* enhancer cluster in situ (Fig. 3). This was done in two successive editing steps. First, the 50 kb enhancer cluster was deleted homozygously from the endogenous *Fgf8* locus using paired sgRNAs without a repair template.

Second, the landing pad was knocked into the deleted locus. In contrast to the *H11* lines, this landing pad carried no CTCF sites: insulators were omitted deliberately so as not to perturb the native chromatin topology of the *Fgf8* locus, which the replaced landscape is intended to operate within.

### BAC integration and backbone removal

The following procedure was applied to both the *H11* and *Fgf8* landing pad lines. Electroporation was carried out using the Neon NxT electroporation system (ThermoFisher, #NEON18SK). Between 3 and 6 μg of each BAC construct and 8 μg of the PhiC31 integrase expression plasmid were co-electroporated into 1-1.5 million mESCs at 1100 V, 30 ms, 1 pulse. After 48 h, cells were split onto DR4 puromycin-resistant feeders and selected with puromycin for 4 days. Resistant clones were picked into 96-well plates on CD1 feeders and genotyped by PCR (Table S5).

To remove the BAC/YAC backbone, positive clones were expanded and transfected with a Cre-t2a-Neo plasmid using FuGENE, as for the CRISPR experiments. Cells were split onto DR4 feeders (6 cm dishes) and selected with neomycin for 48 h. Surviving clones were picked into 96-well plates and genotyped to confirm loss of the backbone. Positive clones were expanded to 6 cm dishes and re-genotyped to confirm on-target, backbone-free integration.

Following PhiC31-mediated integration and Cre-mediated excision, the sequence retained at the integration site comprises, in 5ʹ→3ʹ order: a single residual loxP site, a single loxP511 site, the designed regulatory landscape, the mCherry reporter (in reporter BACs only), and the attR hybrid site. The puromycin selection cassette is removed together with the BAC/YAC backbone, so no selection marker remains in the final allele. All primers used for genotyping BAC integrations are listed in Table S5.

### Validation of transgene integrity by nanopore sequencing

Candidate transgenic mESC clones carrying BAC insertions at the H11 or *Fgf8* loci were grown in the absence of CD1 feeders and allowed to reach confluence in a 6 cm dish. Cells were harvested and 8 micrograms of high molecular weight genomic DNA was extracted using the Puregene Cell Kit (Qiagen, #158043) and sheared to 10-12 kb with a Diagenode Bioruptor, following the manufacturer’s instructions. Sequencing libraries were prepared with the Oxford Nanopore Native Barcoding Kit 24 V14 (SQK-NBD114.24) and sequenced on a PromethION P2 Solo flow cell. Adaptive sampling was used to enrich for the transgene and its integration site with a fasta file comprising the region spanning the integration site with 50 kb flanking regions either side of the BAC insert as a reference. Reads were accepted or rejected in real time by the MinKNOW adaptive sampling module v26.01.15. Post-sequencing base-calling and alignment of reads to custom reference genomes were with MinKNOW v26.01.15 and Dorado v7.13.6. Samtools v1.25; HTSlib v1.25) was then used to convert the resulting sam files to indexed bam files for data visualisation. Custom genomes containing the BAC insertions were generated using *re*form (https://gencore.bio.nyu.edu/reform/). A detailed version of the adaptive sampling protocol used here is currently in preparation.

### Generation of transgenic mouse embryos

Mice were generated from genome-edited mouse G4 ES cells by tetraploid aggregation ^50,51^. Following expansion, confirmed transgenic cell lines (BAC-integrated and/or CRISPR-Cas9 modified) were seeded on CD1 feeders and grown for 2 days before aggregation. Female mice of the CD1 strain were used as foster mothers. Data collection was performed at E10.5 for all experiments except for landscape-replacement experiments (Fig. 3), for which embryos were collected at E13.5.

To generate embryos carrying enhancer-lacZ transgenes, we employed a CRISPR/Cas9 zygote pronuclear microinjection protocol, adapted from published protocols ^47^. Briefly, Alt-R S.p. Cas9 nuclease (IDT, #1081058) and an *H11*-targeting sgRNA (IDT) were pre-complexed for 15 min at room temperature in microinjection buffer (10 mM Tris pH 7.5, 0.1 mM EDTA pH 8.0), then combined 1:1 (v/v) with the enhancer–*lacZ* donor plasmid, giving final concentrations of 8.8 ng/µl Cas9, 25 ng/µl sgRNA and 12.5 ng/µl donor. The mix was centrifuged at maximum speed for 5-10 min at 4 °C and the supernatant used for injection.

Female mice were superovulated and mated to stud males, and fertilised zygotes were collected. The injection mix was delivered into the pronuclei. Injected zygotes were cultured at 37 °C under 5% CO₂ until transfer on the same day, and embryos were transferred into the oviducts of pseudopregnant CD-1 females. F0 embryos were recovered at E10.5, genotyped for correct *H11* integration (genotyping primers provided in Table S4), and stained for β-galactosidase activity. Only embryos with verified site-specific insertion were scored.

### Hybridization Chain Reaction (HCR) RNA-FISH

HCR was performed as previously described, using the v3.0 protocol ^52^ using proprietary reagents from Molecular Instruments: probes, hairpins, probe hybridization buffer, wash buffer and amplification buffer. Mouse embryos (E10.5) were isolated in cold PBS 1x, fixed with 4% paraformaldehyde overnight, washed three times with PBS 1x for 5 minutes and dehydrated with increasing Methanol concentration (25%, 50%, 75% and 100%), diluted in PBST (PBS 1x with Tween 0.1%), for 10 minutes each, on ice. Embryos were stored in Methanol 100% at -20°C until use. Upon starting the HCR protocol, 3-4 whole embryos were transferred to 2mL tubes, rehydrated in decreasing methanol/PBST concentrations (75%, 50%, 25%), washed in PBST, treated with 10ug/mL proteinase K solution for 15 minutes and washed in PBST. This was followed by postfixing in 4% PFA for 20 minutes and 3 washes in PBST. For the detection stage, embryos were incubated in probe hybridization buffer (37°C) with mCherry and Fgf8 probes (pre-designed and ordered from Molecular Instruments), overnight at 37°C in an incubator with rotation. The day after, embryos were washed with the wash buffer at 37°C and with 5x SSCT at room temperature. Hairpins h1 and h2 for each amplifier (30 pmol each) were separately snap-cooled by heating to 95 °C for 90s and cooling to room temperature in the dark for 30 min. To fluorescently label the probes, snap-cooled hairpins were added to amplification buffer and embryos were incubated overnight at room temperature in the dark. On the last day, embryos were washed several times with 5x SSCT containing DAPI at room temperature. Prior to clearing, embryos were washed three times with 0.02 M phosphate buffer (PB, 0.025M NaH2PO4, and 0.075M Na2HPO4, pH 7.4). Embryos were transferred to Ibidi chambers and cleared with a few drops of RIMS (13% Histodenz [Sigma-Aldrich #D2158] in 0.02M PB). Embryos were kept at 4 °C for at least one day before imaging.

Probe sets against *Fgf8* and mCherry were designed and supplied by Molecular Instruments and comprise 11 and 12 probe pairs respectively. The *Fgf8* probe set detects the endogenous, modified Fgf8-p2a-CFP transcript. Probes were paired with amplifiers B2 and B1, labelled with Alexa 546 and Alexa 647 respectively.

### Batch design and normalisation

To limit technical variation arising from differences in collection date and storage duration - including mRNA decay and tissue degradation - HCR staining and imaging were performed in batches, each comprising embryos collected within at most three months. Every batch included control embryos carrying *SynWT*, against which all other genotypes in that batch were compared. For each embryo, single-cell log2(mCherry/Fgf8) values were centred on the median of the *SynWT* control embryos of the same batch, so that all comparisons are within-batch. A total of five batches were processed; batch composition and per-embryo distributions are shown in Fig. S5.

### Confocal microscopy

Cleared embryos in Ibidi chambers were imaged on a Zeiss LSM 880 laser-scanning confocal microscope (AxioObserver stand) equipped with a 32-channel GaAsP Airyscan detector, using a Plan-Apochromat 10×/0.45 M27 air objective. Selected embryo regions were scanned as z-stacks. Three tracks were acquired sequentially: DAPI (405 nm diode laser), the *Fgf8* HCR probe (Alexa 546; 561 nm DPSS laser) and the mCherry HCR probe (Alexa 647; 633 nm HeNe laser). Laser transmission was set to 8%, 4% and 20% of nominal power (30, 20 and 5 mW) respectively, with detector gains of 800, 800 and 900 V and zero digital offset and digital gain. Stacks were acquired in Airyscan Fast mode at 1924 × 1924 pixels, with a voxel size of 0.439 × 0.439 × 7 μm, 2× frame averaging and a pixel dwell time of 1.08 μs. Airyscan images were reconstructed in ZEN using 3D Airyscan processing with the filter strength set manually to 3.0 and applied identically to every image in the study, without baseline shift.

In Airyscan mode the confocal pinhole is replaced by an array of 32 detector elements, each acting as a sub-Airy-unit pinhole; the signals are computationally reassigned during reconstruction. At the sampling used here, this was exploited for its gain in signal-to-noise ratio rather than for improved spatial resolution. Within each batch, laser power, detector gain, digital offset, pixel dwell time, pixel size, bit depth, line averaging and z-step were held identical across all genotypes, and were set on control embryos as to prevent any voxels in either reporter channel reaching detector saturation.

### Image segmentation and single-cell quantification

Airyscan-reconstructed stacks were analysed with a three-stage workflow: nuclear segmentation in arivis Vision4D, followed by two custom FIJI/ImageJ macros that define the apical ectodermal ridge and measure per-cell intensities. Pipelines and custom macros will be available upon publication.

### Nuclear segmentation

CZI stacks were imported into arivis Vision4D 4.1.2 (Zeiss) and segmented using a Cellpose-based pipeline. The DAPI channel was selected as the sole input and background-corrected (automatic correction, bright-structure-preserving morphological subtraction, sphere structuring element of radius 1.76 μm, normalisation diameter 2.20 μm, per-plane averaging). Nuclei were then segmented with the Cellpose “CP” model applied plane-by-plane in two dimensions, with an expected object diameter of 4.0, flow threshold 0.5, probability threshold −5.0 and Gaussian smoothing of the network output (σ = 2.4); no minimum size filter was applied. Segmented objects were exported as one label image per optical plane.

### Definition of the apical ectodermal ridge

The AER was delimited for each embryo by an automated custom FIJI macro. The stack was sum-projected along z and the mCherry and *Fgf8* channels were added together; the resulting image was thresholded automatically (Yen method), the largest connected region retained and objects smaller than 5,000 pixels discarded, giving the AER outline. This region was skeletonised and its geodesic diameter computed to define the longest path through the structure, which was interpolated at 50-pixel intervals and smoothed to give the AER midline. Both regions were stored as ImageJ ROIs for each embryo.

### Single-cell intensity measurement

Per-cell intensities were measured by a second custom FIJI macro. For each embryo the raw stack and the corresponding per-plane label image were loaded, and labels were dilated by 3 pixels (≈ 1.3 μm) so that measurements capture perinuclear cytoplasmic HCR signal in addition to the nucleus. A whole-tissue region was derived from a maximum projection of the DAPI channel (Li threshold, largest connected region, minimum 200,000 pixels), and the AER outline and midline ROIs from the previous step were loaded alongside it.

Within the tissue region, the mean intensity, standard deviation and volume of every labelled object were measured in each of the three channels (MorphoLibJ, Intensity Measurements 2D/3D), and object voxel counts, bounding boxes and Crofton surface areas recorded (Analyze Regions 3D). Labels were then restricted to the AER outline and the same measurements repeated, yielding per-cell intensities for AER cells specifically. The analyses reported here use the AER tables.

No background subtraction was applied to the mCherry or *Fgf8* channels at any stage; the background correction described above was applied only to the DAPI channel used to define objects.

### Statistical analysis of single-cell reporter output (AER)

All downstream analysis was performed in R, using the dplyr, readr, purrr, stringr, tidyr, ggplot2, ggbeeswarm, scales and emmeans packages. Per-cell intensity tables for AER cells were joined by object label, giving one row per segmented AER object with its mCherry, *Fgf8* and DAPI mean intensities. For each cell, transgene output was expressed as the log2 difference, log2(mCherry) − log2(*Fgf8*). This was used for the main comparisons, being variance-stabilised and symmetric about equal output. Expressing output as a within-cell ratio to endogenous *Fgf8* normalises for staining efficiency, imaging depth and tissue-intrinsic differences in detection, which cannot be matched across embryos by acquisition settings alone. Intensities were used as measured, without background subtraction.

Embryos were grouped into five batches corresponding to the five staining and imaging sessions, each of which included *SynWT* control embryos. The embryo was treated as the experimental unit throughout. Each embryo was summarised by the median of its cells, giving one value per embryo. For display, per-embryo values were centred on the mean of the control embryos of the same batch, so that the control sits at zero on the log scale and genotypes from different batches can be shown on common axes. For statistical testing, uncentred per-embryo values were used and the batch effect was estimated within the model instead (see below).

Per-embryo values were analysed with a linear model including genotype as a fixed effect and imaging batch as a blocking factor, and each construct was compared with *SynWT* using Dunnett’s many-to-one procedure, which controls the family-wise error rate while accounting for the correlation induced by a shared control group. Effects are reported as log2 fold-changes and family-wise adjusted P values. Genotypes were always represented by more than three embryos.

Conclusions were unchanged when embryos were summarised by the mean rather than the median; when embryos were weighted by the number of cells contributing to their summary; and under a within-batch permutation test in which genotype labels were reassigned within each batch, preserving batch structure and group sizes under the null. The permutation null was enumerated exactly where the number of distinct arrangements was tractable and estimated from 20,000 random draws otherwise.

As a negative control for the normalisation, *Fgf8* intensity was analysed on its own with the same model and contrasts. Because *Fgf8* is the denominator of the reported ratio, a genotype effect on *Fgf8* itself would mean that part of any apparent change in reporter output arises from the normaliser rather than the reporter. No genotype differed significantly from control in *Fgf8*. Analysis scripts will be made available upon publication.

### Quantification at the midbrain–hindbrain boundary

The midbrain–hindbrain boundary lies deeper within the embryo than the apical ectodermal ridge, and DAPI staining at that depth was not consistent enough to support reliable nuclear segmentation. Single-cell quantification was therefore not attempted for this tissue. *Fgf8* at the midbrain–hindbrain boundary also forms a compact expression domain, so the domain itself is the natural unit of measurement, and this tissue was quantified accordingly.

Confocal z-stacks were projected along z as both maximum- and sum-intensity projections. The *Fgf8* channel of the maximum projection was smoothed with a 50-pixel mean filter and thresholded automatically (Li method); connected regions above a minimum area were retained and combined into a single region of interest delimiting the *Fgf8* expression domain. The region is therefore defined by the *Fgf8* channel alone and is independent of reporter intensity. Each region was inspected manually and accepted or rejected before measurement. Mean intensities of the mCherry, *Fgf8* and DAPI channels were measured within this region on both projections, together with region area and shape descriptors, and an overlay of the region on the image was retained for every embryo as a quality-control record. Each embryo contributed a single region, and reporter output was computed per embryo as log2(mCherry) − log2(*Fgf8*), as for the AER.

Per-embryo values were analysed with the same linear model and contrasts as the AER data: genotype as a fixed effect, imaging batch as a blocking factor, and each species compared with the mouse control using Dunnett’s many-to-one procedure. Effects are reported as log2 fold-changes and family-wise adjusted P values. Genotypes represented by fewer than three embryos were summarised descriptively and not tested. Values measured on maximum-intensity projections are reported; sum-intensity projections gave equivalent results.

### LacZ reporter assay

Enhancer-lacZ reporter constructs were generated by cloning selected elements upstream of the Fgf8 full promoter (chr19:45,742,721-45,746,378, mm10, same as for reporter BACs) driving lacZ, using the element coordinates listed in Table S4. The plasmids also contained homology arms for targeting CRISPR knock-ins to the H11 locus. Constructs were delivered by pronuclear injection (see below), and each embryo was genotyped independently to confirm on-target knock-in. Primers are listed in Table S4.

Whole-mount lacZ reporter staining was performed as previously described with minor adjustments ^53^. E10.5 mouse embryos were dissected in cold PBS, fixed in 4% paraformaldehyde (PFA) in PBS on ice for 20 min and washed three times in PBS. Embryos were then incubated in staining solution (0.5 mg/ml X-gal, 5 mM potassium ferrocyanide, 5 mM potassium ferricyanide) in lacZ buffer (2 mM MgCl2, 0.01% sodium deoxycholate, 0.02% Nonidet P-40 in PBS) at 37°C. Staining was performed for fixed durations (2h, 6h or 24h). Following staining, embryos were washed in PBS and stored at 4°C in PBS with a drop of 4% PFA, in the dark. Embryos were imaged using a ZEISS SteREO Discovery.V12 with cold light source CL9000 microscope and Leica DFC420 digital camera.

### FACS

Mouse embryos (E10.5) were harvested in cold PBS 1X, and tissues of interest (limb and posterior head) were dissected and collected into 1.5 ml eppendorf tubes. Tissues were trypsinized for 5 - 8 minutes at 37°C, with gentle pipetting at least 3 times. Trypsinization was stopped with cold sorting buffer (10% FCS diluted in PBS 1x, supplemented with Roche Protease inhibitor #04693116001 and ROCK inhibitor AbMole, M1817). Dissociated tissues were passed through a filter (Scienceware, 40 μm, Flowmi Cell Strainer), spun down at 500g for 5 minutes at 4°C, and resuspended in cold sorting buffer.

Live cells were sorted in a BD FACSAria II instrument, with sample cooling at 4°C. Gating for viable cells was based on cell size (forward/side scatter) and exclusion of doublets. Cells were further gated based on CFP reporter expression from the modified endogenous *Fgf8* locus (Fgf8-p2a-CFP). For limb samples, all CFP-positive cells originated from the AER, as verified under a stereoscope. Likewise, for the dissected caudal regions of E10.5 heads, CFP-positive cells corresponded to the Fgf8-positive midbrain-hindbrain boundary. Both CFP and mCherry were recorded for further single-cell based reporter quantifications between mouse embryos carrying different BACs. A range of 3,000 to 10,000 CFP+ cells were collected per sorting round, for use in downstream ATAC-seq experiments.

Viability was assessed by forward and side scatter. Gates for CFP and mCherry were set on non-transgenic embryos. Each sorted sample was prepared from a pool of at least three embryos of the same genotype, dissected and dissociated together; the pool, not the cell, constitutes the unit of replication.

### FACS data analysis

Initial FACS analyses were performed in FlowJo v10, and biexponentially transformed “scale” values were exported as CSV for the CFP+ sorted population only. The CFP+ gate was set manually on the CFP versus mCherry plot and applied consistently across samples. Downstream analysis was performed in R (dplyr, tidyr, readr, ggplot2, ggbeeswarm, emmeans, lme4, lmerTest).

For each cell, transgene output was computed as log2(mCherry/CFP), i.e. reporter output normalised to endogenous *Fgf8* output in the same cell, mirroring the imaging readout. Cells with a non-positive value in either channel were excluded, as the log ratio is undefined. Every per-cell ratio, and the per-sample medians derived from them, were divided by a single control reference, the mean of the SynWT samples’ median ratios, placing the control mean at 0 on the log2 scale.

Violin plots (Figs. 2, 3) show the distribution of the per-cell log2 ratio, with per-sort medians overlaid as individual points. N refers to the number of sort rounds and n to the number of single cells contributing to the displayed distribution. Ratios are plotted on a log2 scale throughout, to match the imaging analysis. For display, violin plots were drawn from a random subsample of at most 10,000 cells per sample; all reported statistics were computed on the complete cell set.

Each FACS sample is an independent pool of embryos, collected on a separate day with an independent dissociation, and is the unit of replication; single cells were not treated as independent observations. Genotypes were compared to SynWT in a linear model on per-sort median log2 ratios, reporting an overall F test for genotype followed by multiplicity-adjusted Dunnett contrasts (emmeans).

### ATAC-seq

ATAC-seq was performed as previously described ^54^, with adaptations. Sorted Fgf8-p2a-CFP-positive cells from different embryo tissues (limb and caudal head) were isolated via FACS and collected on cold sorting buffer (10% FCS diluted in PBS 1x, supplemented with Protease inhibitor #04693116001 and ROCK inhibitor AbMole, M1817). Cells were spun down at 500g for 5 minutes at 4°C, resuspended in 50 μl of nuclei extraction buffer (10 mM Tris·Cl, pH 7.4, 10 mM NaCl, 3 mM MgCl_2_ and 0.1% (v/v) Igepal CA-630) and directly spun down at 500g for 10 minutes at 4°C.

Extracted nuclei were tagmented for 30 minutes at 37°C, with gentle rotation on a tabletop shaker (300 rpm) using the Illumina Tagment DNA Enzyme and Buffer Small Kit (Illumina, #20034197). Tagmented DNA was then purified using MinElute Reaction Clean up kit, eluted in 11 μl of elution buffer and stored in -20° C, if not immediately processed further. Barcoded adapters were added to the transposed fragments by PCR. To avoid saturation in our PCR, we initially performed 5 cycles and extracted a 5 μl aliquot for qPCR to identify the number of cycles required without overamplification. Nextera qPCR primers were used for the amplification. The remaining 45 μl of the PCR reaction were then amplified for the desired number of cycles which never exceeded 12 in total. Finally, samples were purified on AMPure XP beads and eluted in 20 μl. Concentration was measured with Qubit and the quality of the samples was estimated by Bioanalyzer analysis. ATAC-seq samples were sequenced at 150 bp paired-end reads. Libraries were prepared from independent pools of FACS-sorted nuclei collected from separate embryo pools (i.e. biological replicates)

### ATAC-seq data processing

Sequencing reads were processed with a custom Snakemake (v9.23) workflow that will be available upon publication. Adapters were removed with fastp v0.23.4 using paired-end adapter autodetection, with all other parameters at their defaults; read pairs with more than 40% of bases below Q15, more than five ambiguous bases, or a post-trimming length below 15 nt were discarded. Trimmed reads were aligned with BWA-MEM v0.7.19 at default parameters. For each transgenic line, reads were aligned to a line-specific custom reference assembly in which the sequence-verified BAC insert is placed at the integration site within mm10 (see “Custom reference assemblies”), so that reads derived from the transgene align to their true synthetic context rather than being forced onto the endogenous locus. The exceptions were the lines carrying enhancer deletions (*SynAERDel* and *SynATACDel*), which were mapped to the *SynWT* custom genome, and were inpected for lack of signal in the deleted regions.

Alignments were restricted to properly paired primary alignments (samtools view -f 2 -F 3332, excluding unmapped, secondary and supplementary records), and reads mapping to chrM were removed at the same step. Mate-pair information was then corrected with samtools fixmate -m, alignments were coordinate-sorted, and duplicates were removed with samtools markdup -r (samtools v1.22 throughout).

This filtering does not remove reads that are ambiguous between the transgenic insert and the endogenous locus. BWA-MEM reports a single primary alignment per read and does not emit secondary records by default; a read mapping equally well to both copies is placed at one of them arbitrarily, and the ambiguity is recorded as a mapping quality of 0 rather than as a secondary-alignment flag. Such reads are therefore retained at this stage and are present in the rmDup tier, which consequently reports the total accessibility at each element without attributing it to a copy. They are removed only by the MAPQ threshold of the unique tier (below). For the same reason the rmDup alignments, rather than any MAPQ-filtered set, are the input to the allele-apportionment described below.

Three nested sets of alignments were retained per sample. The **rmDup** tier comprises all properly paired, non-mitochondrial primary alignments after duplicate removal, but keeping reads that align perfectly to both the synthetic and endogenous locus, with a MAPQ == 0. The **unique** tier additionally requires MAPQ ≥ 30 (ENCODE convention), effectively removing those ambiguous reads. We also generated a **stringent** tier, requiring MAPQ ≥ 50, soft-clipped bases ≤ 10% of read length, and mismatches and indels (NM tag) ≤ 5% of read length, applied with a custom script (filter_softclip.py).

The synHuman insert carries human orthologous sequence containing SINE/Alu elements absent from the mouse locus. Self-alignment of the insert identified 23 near-duplicate Alu intervals (126–428 bp) distributed across the construct, and the resulting coverage spikes persist through conventional MAPQ ≥ 30 filtering; the ENCODE blacklist does not cover them, as it contains no intervals near the *Fgf8* locus. Rather than excluding these intervals a priori, we retained them in all assemblies and relied on the stringent tier to suppress non-uniquely-placed reads. The human orthologue of E61 contains a 286 bp Alu insertion occupying ∼22% of the 1,299 bp element. Unlike the other repeat copies, this interval retains substantial coverage under stringent filtering: 47 and 117 properly paired fragments in synHuman replicate 1 and 2 respectively, all at MAPQ 60. Other repeats in the locus had negligible coverage after stringent filtering. Because BWA-MEM assigns mapping quality to properly paired alignments using the placement of both mates, fragments spanning the repeat/non-repeat boundary are unambiguously positioned by the mate anchored in unique flanking sequence. Accessibility at E61 is therefore measured from uniquely placed fragments across the full element, including the repeat, and is not an artefact of multi-mapping. Coverage tracks were generated for each tier with deepTools bamCoverage v3.5.5 at 50 bp bin size, normalised to 1× genome coverage (RPGC, --effectiveGenomeSize 2652783500).

### Allele-apportioned coverage tracks for visualization

At the conserved regulatory elements the transgenic insert on chr11 and the endogenous *Fgf8* locus on chr19 are near-identical in sequence, so BWA-MEM cannot determine a read’s origin and assigns it MAPQ == 0. Tracks restricted to uniquely mapping reads consequently show coverage gaps at precisely the elements of interest. These gaps are not a processing artefact: the alignments carry no information about which copy such reads derive from.

To visualise accessibility across these elements we generated allele-apportioned tracks. Each ambiguous read was assigned to one copy using per-element allelic ratios estimated independently by expectation-maximisation in salmon from the unambiguous reads of the same element (see “Allelic quantification”). Alignments were partitioned exactly into uniquely mapping (MAPQ ≥ 30) and ambiguous (MAPQ < 30) classes, using duplicate-removed, properly paired, non-mitochondrial primary alignments. For each element with endogenous fraction *r*, ambiguous reads overlapping that element were collected from both the chr11 and chr19 intervals and pooled before assignment: BWA-MEM places each ambiguous read at one locus or the other arbitrarily, so pooling first makes the result independent of that arbitrary placement. Each pooled read was then assigned in its entirety to the insert with probability 1 − *r* and to the endogenous locus otherwise, so coverage remains integer-valued and retains the sampling noise of a real pileup. Assignment used a pseudorandom stream seeded per element from the element name (base seed 0), so tracks are exactly reproducible and unaffected by element ordering. Uniquely mapping reads retain their alignment positions throughout; only ambiguous reads are apportioned. Tracks were binned at 50 bp and normalised to 1× genome coverage (RPGC, effective genome size 2,652,783,500); the scale factor was computed from the unfiltered alignments and applied once to the completed track, so that measured and apportioned components carry the same factor and the result is on the same scale as, and directly comparable with, the uniquely mapping tracks.

This procedure was applied to the mouse rearrangement lines only (AER and MHB datasets). These tracks serve visualisation only; quantitative statements derive from the allelic quantification itself or from uniquely mapping reads. The cross-species constructs were excluded: their inserts diverge from the endogenous locus throughout, so few reads are ambiguous.

### Allelic quantifications using Salmon

A reference gentrome diploid for the *Fgf8* landscape was generated for each construct; the landscape was tiled into regions containing the putative enhancers, and each tile used as a feature for allele-specific quantification. The gentromes included a decoy list of genomic regions that will not undergo allele-specific quantification, to ensure more accurate count estimation by Salmon ^55^. The decoys consist of 5kb windows tiling the entire mm10 genome (bedtools makewindows -w 5000; v2.30.0), with the exception of the TADs containing the endogenous and synthetic *Fgf8* landscapes (chr19:45579855-45625231 and chr11:3246374-3296772).

The ATAC-seq fastqs were trimmed with TrimGalore v0.6.10 and quantified to the gentromes using decoy-aware salmon v1.10.3. The raw estimated allelic counts were normalized to the length of each allele and each library size, then used to calculate the counts per kilobase-million (CPKM) of each tile in the regulatory landscape.

Allelic ratios were calculated from CPKMs as the endogenous allele (BL6) over total counts (BL6+ALT). An additional pseudocount of 1 was added across all matrices to avoid zero-based divisions. Statistical significance of the deviation from allelic balance (*mu*=0.66) was calculated using a t-test followed by Benjamini-Hochberg correction.

### Custom reference genomes

For each transgenic line a custom reference assembly was generated from mm10, with a custom Perl script, so that reads (ATAC-seq and Nanopore) originating from the transgene align within their synthetic context rather than being forced onto the endogenous locus. The sequence inserted into mm10 comprised the sequence-verified construct insert, determined by whole-plasmid nanopore sequencing (Plasmidsaurus), flanked on both sides by the landing pad sequence. The same flanking sequence was used for every construct, so the assemblies differ from one another only in the construct itself.

### Interspecies sequence alignments

For the analysis of genome-wide conservation the mouse genome (mm39) was compared against the genomes of Human (hg19), Bat (GCA_056371365.1), and Corn snake (DNAzoo scaffolds based on GCA_001185365.2) via the software LAST (version 1542). The mm39 reference database was generated by calling lastdb8 with options ‘-uMAM8 -R11 -c’. For each pairwise comparison, optimal alignment parameters were determined by the tool last-train (options: --revsym --matsym --gapsym -E0.05 -C2), followed by the actual alignment computation (’lastal8 -m10 -E0.05 -C2 --split-f=MAF+’). Finally, one-to-one alignments were generated via last-split (options ‘-r -m1 -f MAF’). In order to determine orthologous regions (e.g. enhancers) mm39 genomic coordinates were lifted-over to the respective genome. In case of only patial overlap with a conserved block the missing coordinate was interpolated based on the size of the query region.

For visualization of sequence conservation together with the respective data provided by UCSC (Figure 3a), alignments in MAF format were converted into bigMAF format using the recommended conversion scheme for the UCSC Genome Browser(https://genome-euro.ucsc.edu/goldenPath/help/bigMaf.html). Visualizations (Figure 3d,e) of pairwise genome comparison are based on graphics generated by the Generic Synteny Browser.

### Regulatory element predictions

#### Sequence-to-accessibility models

Chromatin accessibility was predicted from DNA sequence with convolutional neural networks developed as part of a manuscript in preparation, where the architecture, training data, hyperparameters and benchmarking are described in full. In brief, one model per cell population takes a one-hot encoded 500-bp sequence as its only input and predicts the log-transformed mean ATAC-seq coverage over the central 200bp of that window in the target population. Models were trained on the mouse reference genome GRCm39, tiled into 500-bp windows at a 50-bp step; chromosomes 3 and 5 were held out for validation and chromosomes 8 and 9 for testing. Four models were used here: the apical ectodermal ridge (AER), the mid-hindbrain boundary (MHB), embryonic forebrain and the tail bud. The AER, MHB and tail-bud models were trained on ATAC-seq of FACS-purified Fgf8-positive populations at E10.5, the same signalling centres assayed in this study, and the forebrain model on published ATAC-seq of E13.5 mouse forebrain from ENCODE (ENCSR903GMO). Predictions depend only on the sequence inside each 500-bp window and the models have no access to the surrounding locus, to the position of an element within the landscape, or to any trans information. Neither the rearranged mouse landscapes nor the non-mouse orthologous sequences are represented in the training data.

#### ATAC-seq coverage over the synthetic landscapes

ATAC-seq reads from each transgenic line were aligned with bwa mem (v0.7.19-r1273) to a line-specific reference consisting of the mouse genome mm10 with that line’s BAC insert placed at the H11 safe-harbour site on chromosome 11. All subsequent steps used SAMtools v1.22.1. Only properly paired reads were kept and unmapped, secondary and supplementary alignments as well as reads on the mitochondrial contig were discarded (view -f 2 -F 3332 -e ‘rname != “chrM”’). Mates were then fixed (fixmate -m) and duplicates removed (markdup -r). For the tracks shown, a final mapping-quality filter was applied, keeping alignments with a mapping quality of at least 30. Alignments were converted to coverage tracks with deepTools bamCoverage. The insert was tiled into 500-bp windows at a 5-bp step and each window was assigned the mean bigWig signal over its full 500 bp. Values were kept linear and smoothed for display with a centred 15-window rolling mean. All tracks are drawn on a common coverage axis.

#### Prediction over the synthetic landscapes

Each construct sequence was tiled into 500-bp windows at a 5-bp step and every window was scored with the AER model (Fig. 4a) or the MHB model (Fig. 4f). Each base was assigned the mean of the log-space predictions of all windows covering it, back-transformed with *expm1*, and smoothed with the same centered 15-window rolling mean as the experimental track.

#### Cross-species alignment and orthologous enhancer sequences

The orthologous enhancer sequences of each species were taken from the landscape sequences used to build the constructs. Each set of orthologous sequences was then aligned in two stages with MAFFT v7.526. The three mammalian sequences (mouse, human, bat) were aligned first with --globalpair --maxiterate 20 --unalignlevel 0.8 --op 1.53 --ep 0.0, and the snake sequence was then added to that alignment with the same settings plus --add, leaving the mammalian columns unchanged. These alignments define the common coordinate for all cross-species panels. E64, the largest element, was partitioned into three partially overlapping 500-bp tiles.

#### Prediction over the orthologous enhancer elements

For the quantification panels (Fig. 4b,g) the orthologous enhancer sequences were scored outside the construct context. Each sequence was tiled into 500-bp windows at a 5-bp step; each window was scored on both strands and the two log1p outputs were averaged before back-transformation with expm1; each base was assigned the mean of the windows covering it; and the element’s score is the arithmetic mean over all its bases. Tile scores (Fig. 4g, tiles 1–3) are a single 500-bp window per tile.

#### Per-nucleotide contribution scores

Contribution scores were computed with DeepLIFT/SHAP as implemented in tangermeme (v0.4.4), using 20 dinucleotide-shuffled versions of each sequence as references (random_state=0). Scores are the projected contributions of the observed base. Each sequence was processed in 500-bp windows at a 5-bp step and each base was assigned the maximum of the scores it received across all covering windows.

#### Motif annotation

Seqlets were called and annotated using the tool TF-MInDi (v1.2.0). For each model, the 1,000 top-scoring non-overlapping 500-bp windows of a genome-wide prediction scan were attributed as above, and seqlets were called with TF-MInDi’s extract_seqlets, which applies the recursive-seqlet algorithm of tangermeme to the projected attribution of each window. TF-MInDi then compares each seqlet to the SCENIC+ v10nr_clust catalog of transcription factor motifs to compute an embedding for each which is used to cluster similar seqlets and assign each cluster a DNA-binding domain with domains taken from the Human Transcription Factors database (v1.01).

## Notes

### Competing Interest Statement

The authors have declared no competing interest.

